# EpiHydra: Robust Multi-Clock Epigenetic Age Estimation via Foundation Model Adaptation

**DOI:** 10.64898/2026.12.08.771391

**Authors:** Barry Ryan, Philip E. Tarr, Johannes Nemeth, Jacques Fellay

## Abstract

More than 50 epigenetic ageing clocks have been published, each derived from a unique but overlapping set of CpGs. Studies of ageing interventions and clinical outcomes typically apply several clocks and rely on their agreement, yet each clock is independently sensitive to technical noise such as missing data. Thus, clocks can disagree for technical rather than biological reasons. Here we present EpiHydra, a deep-learning framework that simultaneously estimates multiple epigenetic clocks from a single shared backbone. EpiHydra adapts the MethylGPT foundation model for ageing using low-rank adaptation, then trains a lightweight head for each clock. We show that this single ageing-adapted representation can reconstruct five established clocks (r *≥* 0.94 for four of five). We further show it improves agreement between clocks while preserving the phenotypic associations that distinguish them. In an independent, non-public cohort from the Swiss HIV Cohort Study, EpiHydra reproduces the published per-clock decrease in epigenetic age acceleration upon successful HIV treatment and the increase associated with smoking. EpiHydra also degrades more slowly than the original linear and principal-component clocks as CpG missingness increases, while matching principal-component clocks in reliability across technical replicates. EpiHydra is therefore a unified, robust and scalable framework for multi-clock epigenetic age estimation.

## Main

Over 50 epigenetic ageing clocks (EACs) have been published ^1^, with more than 170 implemented across two computational packages ^2,3^. Different EACs are typically trained on unique feature sets or optimised for a specific clinical outcome ^4^, and are therefore generally accepted to capture different biological processes of epigenetic ageing. The volume of available clocks and the differences between them, however, create practical challenges. Applying several clocks in a single study can be burdensome to implement, and conflicting estimates across clocks reduces the statistical power of clinical outcomes requiring concordant findings ^5^.

Consequently, disagreement between EACs is usually interpreted as biological ^5^. This has, in-part, motivated the field to move from first-generation clocks, such as Horvath ^6^ and Hannum ^7^, trained to predict chronological age, towards second- and third-generation clocks, such as PhenoAge ^8^ and GrimAge ^9^, which are more strongly associated with clinical outcomes.

However, this does not explain why first-generation clocks can continue to identify statistically significant associations with clinical outcomes ^10^. One explanation is technical noise introduced by missing CpGs. Different clocks are trained on unique feature sets, yet share a bias towards CpGs with high biological variance ^11^. Therefore, even a small number of missing CpGs can affect clocks differently and disproportionately, introducing clock-specific prediction errors. Such errors can attenuate associations with clinical outcomes, so a genuine association may be detected by one clock but missed by another ^5,11^

Principal component (PC) clocks were previously proposed to reduce technical noise by retraining individual clocks on principal components that capture correlations between CpGs ^11^. However, each PC clock is trained in its own principal-component space, and the approach was not designed to address missing data ^11^. Here, we show that PC clocks remain limited by CpG missingness, motivating an alternative solution.

Deep-learning foundation models offer one such alternative. Pretrained on large public methylation corpora, they learn representations that can tolerate missing CpGs without imputation ^12^. However, they have typically been implemented for epigenetic age prediction by fine-tuning a separate model for each target ^12,13^. The computational cost of this approach scales with the number of clocks and may not be necessary considering the high correlations between CpGs.

We therefore present EpiHydra, a robust, deep-learning-based epigenetic age estimator. EpiHydra differentiates itself by using a shared backbone to produce simultaneous and consistent age estimates across multiple clocks. In doing so it tests whether distinct CpG feature sets are necessary to capture distinct ageing processes, or whether the information separating these clocks is recoverable from a single epigenetic signal.

We first introduce the EpiHydra architecture and its two-stage training process, and show its performance in predicting chronological age and five established EACs: Horvath ^6^, Hannum ^7^, PhenoAge ^8^, GrimAge ^9^, and DunedinPACE ^14^. We benchmark EpiHydra against the original linear and PC clock implementations under increasing levels of CpG missingness and across technical replicates of the same individual. We validate EpiHydra in a cohort from the Swiss HIV Cohort Study (SHCS), showing that it reproduces the previously published decrease in epigenetic age acceleration upon successful HIV treatment, and that it detects higher age acceleration in the same individuals during periods of smoking. Finally, we evaluate its performance across multiple tissues and use an interpretability analysis to identify the CpGs that contribute most to each clock head.

## Results

### Multi-clock epigenetic age estimation via foundation model adaptation

EpiHydra, shown in Figure 1b, is a multi-clock epigenetic age estimator that adapts a foundation model for ageing ^12^. The backbone is MethylGPT, a foundation model pretrained to reconstruct stable methylation embeddings across varying numbers of input CpG sites ^12^. As missing CpGs are masked rather than imputed, EpiHydra can produce stable predictions from as little as approximately 15,000 CpG sites. However, MethylGPT was not pretrained in the context of ageing. EpiHydra, therefore, uses low-rank adaptation (LoRA) ^15^ to shift its learned representations towards ageing-relevant features ^12^.

**Fig. 1:**
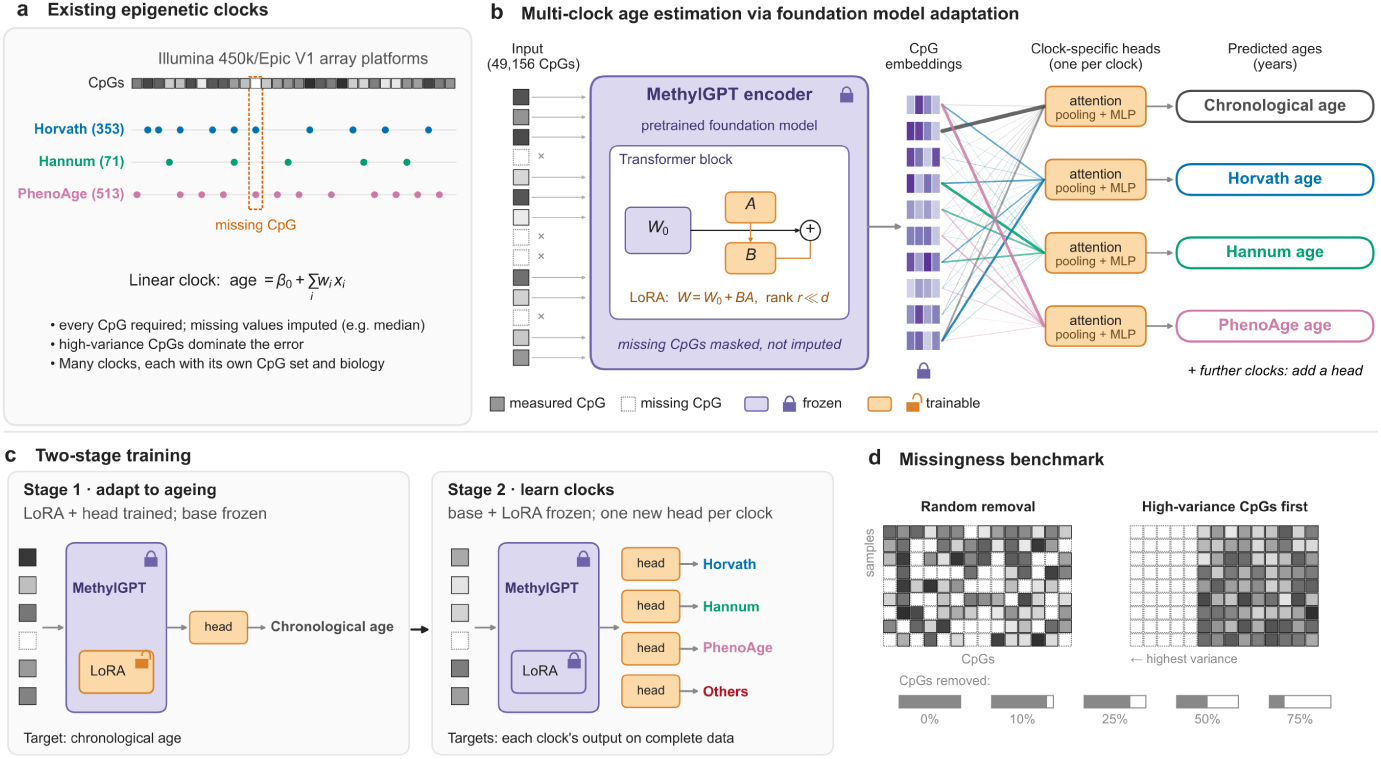
EpiHydra adapts a methylation foundation model to estimate multiple epigenetic clocks from incomplete data. a, Existing epigenetic clocks are linear models defined on clock-specific CpG sets, meaning every CpG is required and missing values must be imputed. b, The EpiHydra architecture accepts a subset of 49,156 methylation *β*-values, which are passed to the pretrained MethylGPT transformer encoder, with missing CpGs masked rather than imputed. The encoder is adapted with LoRA; *W* = *W*_0_ + *BA,* rank *r ≪ d*. The resulting CpG embeddings feed clock-specific heads, each consisting of attention pooling followed by an MLP. c, EpiHydra is trained in two stages. In stage 1, the LoRA parameters and a chronological-age head are trained with the base encoder frozen. In stage 2, the base encoder and LoRA are frozen, and one new head per clock is trained to reproduce that clock’s output computed on complete data. d, EpiHydra is benchmarked under two missingness settings. CpGs are removed either at random or in order of decreasing variance (high-variance CpGs first).

**Fig. 2:**
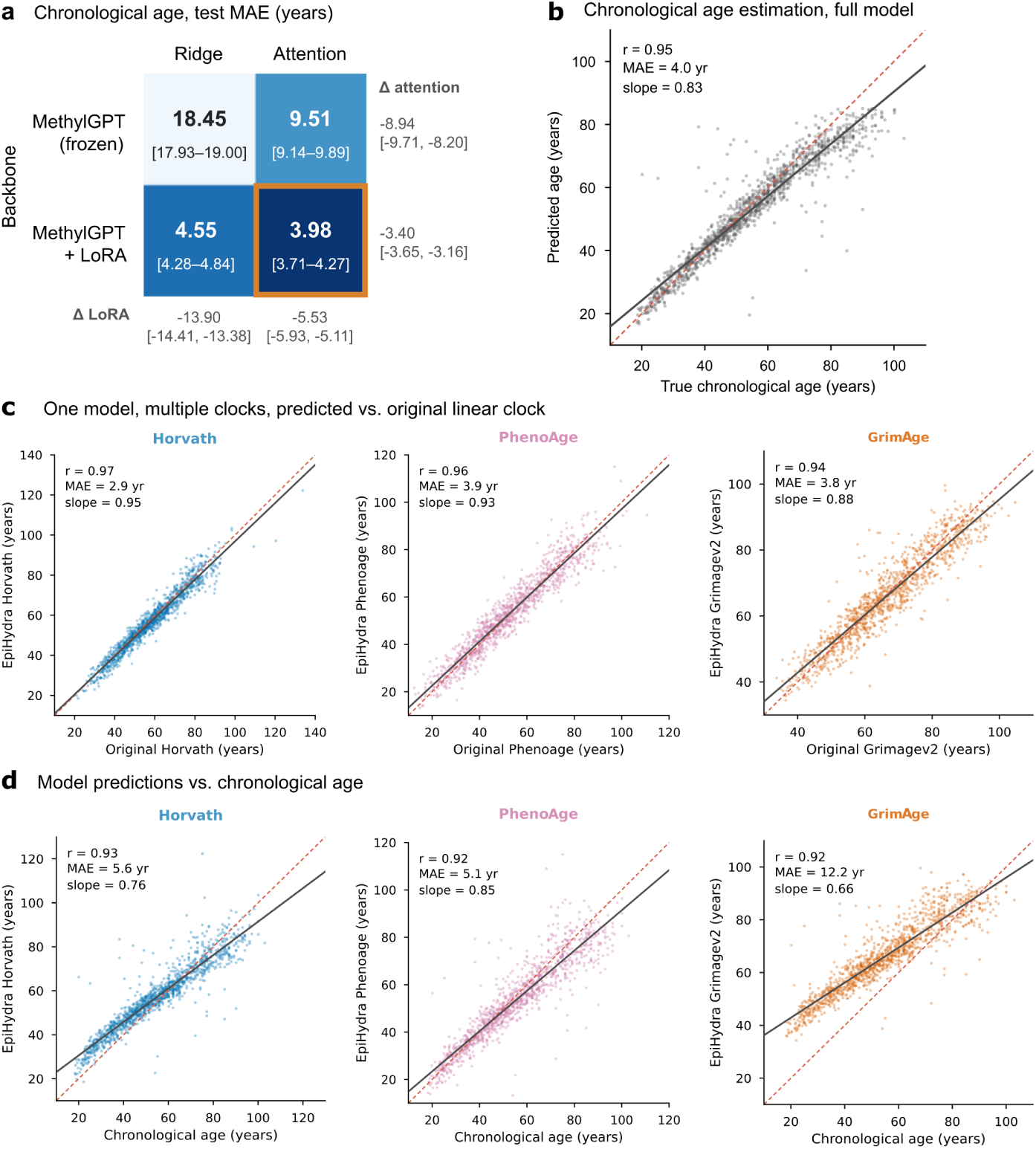
EpiHydra accurately predicts chronological age and multiple epigenetic clocks. a, The MethylGPT backbone with LoRA and an attention head outperform MethylGPT only and ridge benchmarks. Values are MAE, with 95% confidence intervals from 2000 bootstrap resamples on the test set. b, EpiHydra-predicted versus true chronological age in the held-out test set. c, EpiHydra predictions versus the original linear Horvath, PhenoAge and GrimAge clocks computed on complete data. d, EpiHydra clock predictions versus chronological age. For a–d, n = 1,239 independent samples from the held-out test set. Equivalent results for Hannum and DunedinPACE are shown in Supplementary Fig. 4.

EpiHydra’s training proceeds in two stages, illustrated in Figure 1c. In Stage 1, LoRA is applied to the frozen MethylGPT backbone and trained with a single prediction head targeting chronological age. This moves the learned embedding space of MethylGPT towards an ageing-relevant representation without changing the pretrained weights of MethylGPT. In Stage 2, this entire backbone is frozen and multiple attention heads can be trained to predict previously published EACs.

This design offers substantial computational advantages. Because all clocks share a single backbone, a single forward pass through the network simultaneously produces predictions for every clock head. The cost of adding a new clock therefore reduces to training one additional attention head. This is a fraction of the cost of training an independent backbone and EpiHydra has the capability to train multiple new heads simultaneously. As shown in Supplementary Figure 3, inference time scales approximately linearly with the number of samples and grows only modestly with the number of clock heads, whereas running separate models per clock incurs a proportional increase in both memory and compute.

As MethylGPT was pretrained to handle missing inputs, EpiHydra inherits the ability to produce stable embeddings when CpGs are missing. This robustness was evaluated under two missingness strategies, shown in Figure 1d. Random removal of CpG sites, and systematic removal of the highest-variance CpGs first. Systematic removal of high-variance CpGs is more damaging to EAC predictions than random missingness (Figure 3), since these sites carry disproportionate signal ^11^. To limit EpiHydra’s reliance on any single high-variance site, both missingness strategies were applied during training (see Methods).

**Fig. 3:**
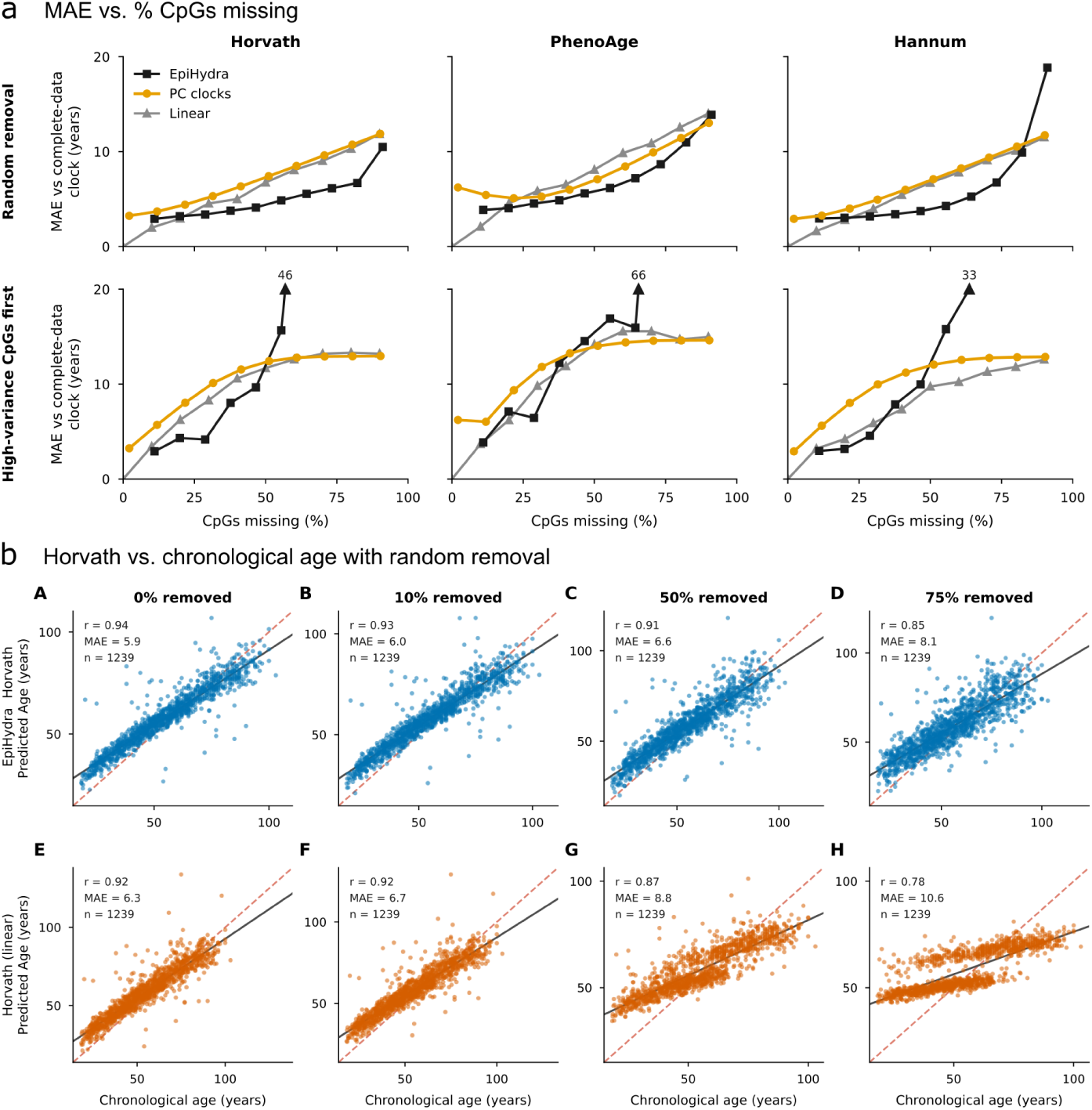
EpiHydra is robust to missing CpGs. a, Comparison of EpiHydra, PC clocks, and the original linear clocks under random removal and under removal of high-variance CpGs first. Clocks are compared on their MAE relative to the corresponding original linear clock computed on complete data. Points show the mean across 10 draws for PC and linear clocks, and independent per-sample random masks for EpiHydra. Equivalent results for GrimAge and DunedinPACE are shown in Supplementary Fig. 5. b, Horvath age is plotted against chronological age across increasing levels of random missingness for EpiHydra and the original Horvath clock. The original Horvath clock exhibits poorer performance and a stronger regression-to-the-mean effect as missingness increases. For a–b, n = 1,239 independent samples from the held-out test set.

### Multi-clock epigenetic age estimation

EpiHydra was evaluated under four configurations to identify the optimal architecture. As shown in Figure 2a, predicting directly from the MethylGPT embeddings resulted in substantially higher mean absolute error (MAE) and poorer clock performance. This finding demonstrates that LoRA improves age prediction. Among the prediction heads, the attention-based head outperformed ridge regression, suggesting that selectively focusing on specific CpGs improves performance. This finding is intuitive, considering that only a subset of CpGs are associated with ageing. Overall, the optimal combination was the MethylGPT backbone with LoRA adaptation and an attention-based head, which we call EpiHydra.

The performance of EpiHydra for chronological age prediction during stage 1 training is shown in Figure 2b. On the independent held-out test set, EpiHydra achieved a Pearson correlation of 0.95 and an MAE of 4 years. On the 15% held-out test set during training, performance was higher, with a Pearson correlation of 0.98 and an MAE of 2.54 years. EpiHydra therefore achieves performance comparable to state-of-the-art within its training distribution while generalising robustly to out-of-distribution data. Since MethylGPT was trained on a large corpus of public repositories, a stricter out-of-distribution evaluation is also conducted using non-public data from the SHCS (see Capturing age acceleration in HIV).

Figures 2c and 2d demonstrate EpiHydra’s performance against three well-established published EACs ^6,8,9^. The performance of EpiHydra - Hannum ^7^ and EpiHydra - DunedinPACE ^14^ is shown in Supplementary Figure 4a-b. When compared directly to each clock’s own age predictions, EpiHydra achieves a Pearson correlation above 0.94 and an MAE below 6 years for four out of the five clocks. EpiHydra exhibits the weakest agreement on DunedinPACE (r = 0.66), which is not an ageing clock but a pace-of-ageing clock. This demonstrates the flexibility of the EpiHydra methodology and that its single shared ageing representation can reconstruct a clock that is designed to be independent of chronological age ^14^.

Figure 2 also demonstrates that each head learns a distinct ageing signal. In Figure 2d, EpiHydra - GrimAge has a much higher MAE against chronological age than EpiHydra - Horvath (12.2 versus 5.6 years), yet reproduces the original GrimAge predictions to within 3.8 years (Figure 2c). Such a result is only possible if each attention head has learnt a unique signal. This is further demonstrated in Supplementary Figure 4c, where EpiHydra recovers each clock’s distinct age acceleration, with correlations ranging from r = 0.57 for GrimAge to r = 0.86 for Hannum.

### Robustness to missing CpGs

EpiHydra demonstrates robust performance under both random and systematic high-variance CpG removal. As per Figure 3a, under random missingness, EpiHydra consistently outperforms both linear and PC clock ^11^ implementations across all levels of missingness. Under high-variance CpG removal, EpiHydra again outperforms both linear and PC clock implementations up to approximately 40% missingness, beyond which its error increases sharply. The held-out test set was missing approximately 10% of the 49,156 CpGs required by the MethylGPT backbone, so EpiHydra results begin at 10% missingness in Figure 3a. The robustness of EpiHydra - GrimAge and EpiHydra - DunedinPACE is shown in Supplementary Figure 5. As the original GrimAge ^9^ uses chronological age as a feature, removing CpGs simply collapses predictions to chronological age, giving near-perfect performance. For DunedinPACE, there is no PC clock version, therefore there is no benchmark other than the original implementation.

Figure 3a evaluates each model relative to the predictions of the original linear clock at 0% missingness. Therefore, linear clocks serve as their own ground truth, yielding apparent perfect metrics at 0% by construction. To provide a more direct comparison, Figure 3b evaluates both EpiHydra and the linear Horvath clock against chronological age in the held-out test set of healthy participants. Across all levels, EpiHydra shows lower MAE and higher correlation with chronological age than the linear clock implementation. Further, panel H illustrates the regression-to-the-mean effect that emerges in the linear clock under high missingness. Note, in Figure 3b, the percentage of CpGs removed reflects additional missingness beyond the *∼*10% already absent in EpiHydra’s test set.

### Reduced technical noise in clock estimates

EpiHydra clock implementations show reduced technical noise in replicate samples, as per Figure 4. The original, PC-based and EpiHydra implementations were compared on 72 repeat samples from 36 individuals in the GSE55763 cohort. Relative to the original clocks, EpiHydra achieves a higher intraclass correlation coefficient (ICC) and a lower mean absolute difference between replicates. Further, EpiHydra shows comparable reliability to PC-based clocks, which were designed to overcome this specific issue. Of note, EpiHydra achieves a similar mean absolute difference to the original GrimAge clock despite not using chronological age as a feature, which the original clock does.

**Fig. 4:**
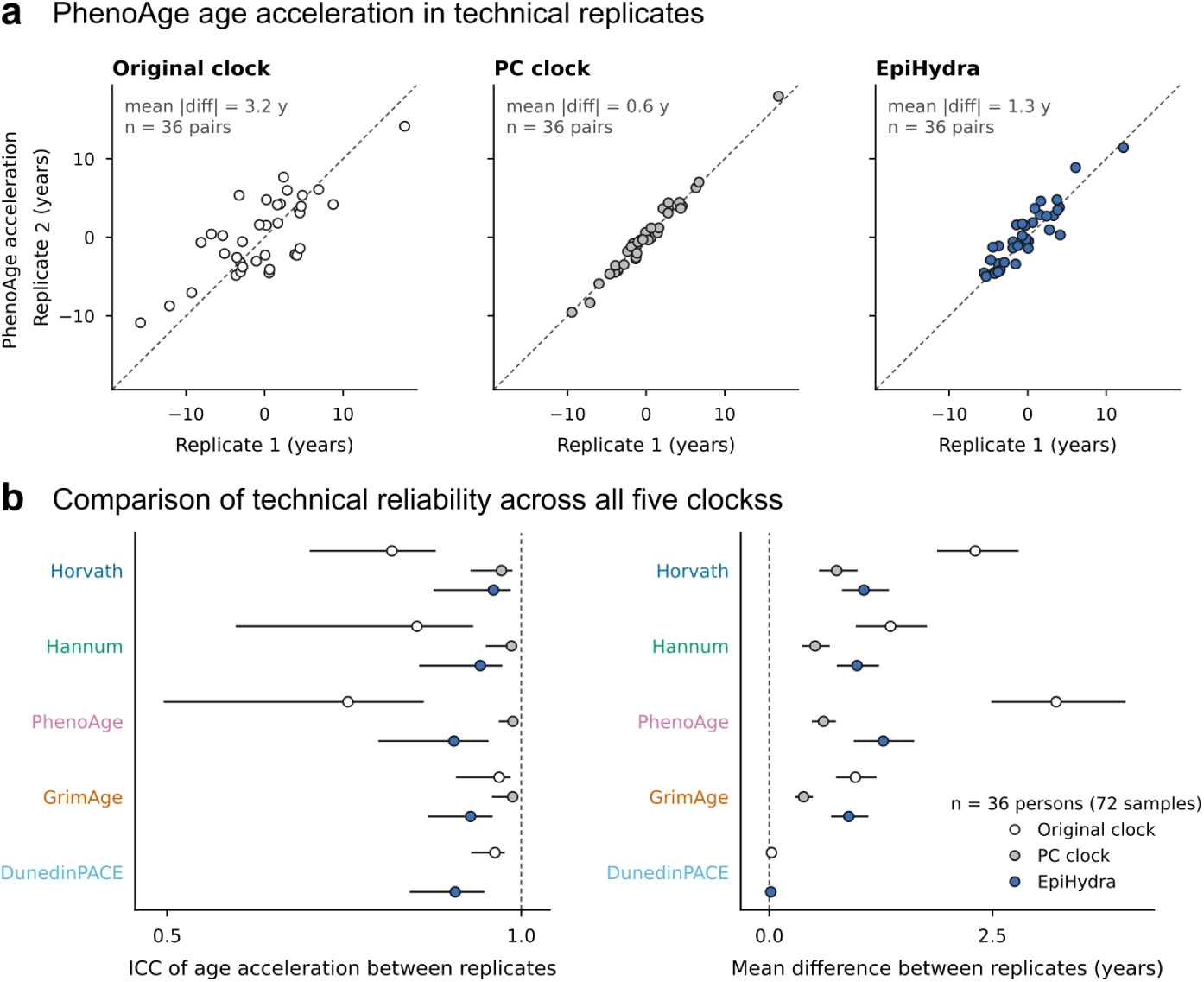
EpiHydra reduces technical noise in epigenetic clock estimates. a, PhenoAge age acceleration in 36 individuals whose blood DNA was measured twice on the Illumina 450K array (GSE55763), computed with the original clock, PC-PhenoAge and EpiHydra. b, ICC and mean absolute difference between replicates, for all five clocks and all three implementations. Higher ICC and lower mean difference both indicate less technical noise. Error bars are 95% confidence intervals from bootstrapping individuals (2,000 resamples). n = 36 individuals (72 samples) throughout.

### Capturing age acceleration in HIV

As MethylGPT was trained on a large corpus of CpGs across the public domain, we further evaluated EpiHydra on a non-public dataset from the SHCS. Figure 5a shows strong agreement between EpiHydra and three of the five original linear clock implementations. Across the 4 age-based clocks EpiHydra achieved Pearson correlations of *r*= 0.91–0.95 and MAE of 3.8–7.0 years, with a correlation of *r*= 0.68 and MAE of 0.1 pace-years for EpiHydra - DunedinPACE. These results are not directly comparable to the healthy cohort results in Figure 2 as all SHCS participants are HIV-positive. However, these metrics are consistent with previously published linear clock implementations in HIV cohorts. For example, Horvath has previously achieved *r ≈* 0.8 with an MAE of 3.9 years ^16^, Hannum correlations of *r ≈* 0.8 with mean epigenetic age acceleration of 1.4–4.9 years ^17^, and PhenoAge correlations of *r ≈* 0.8 with mean epigenetic age acceleration of 7.3 years ^18^.

**Fig. 5:**
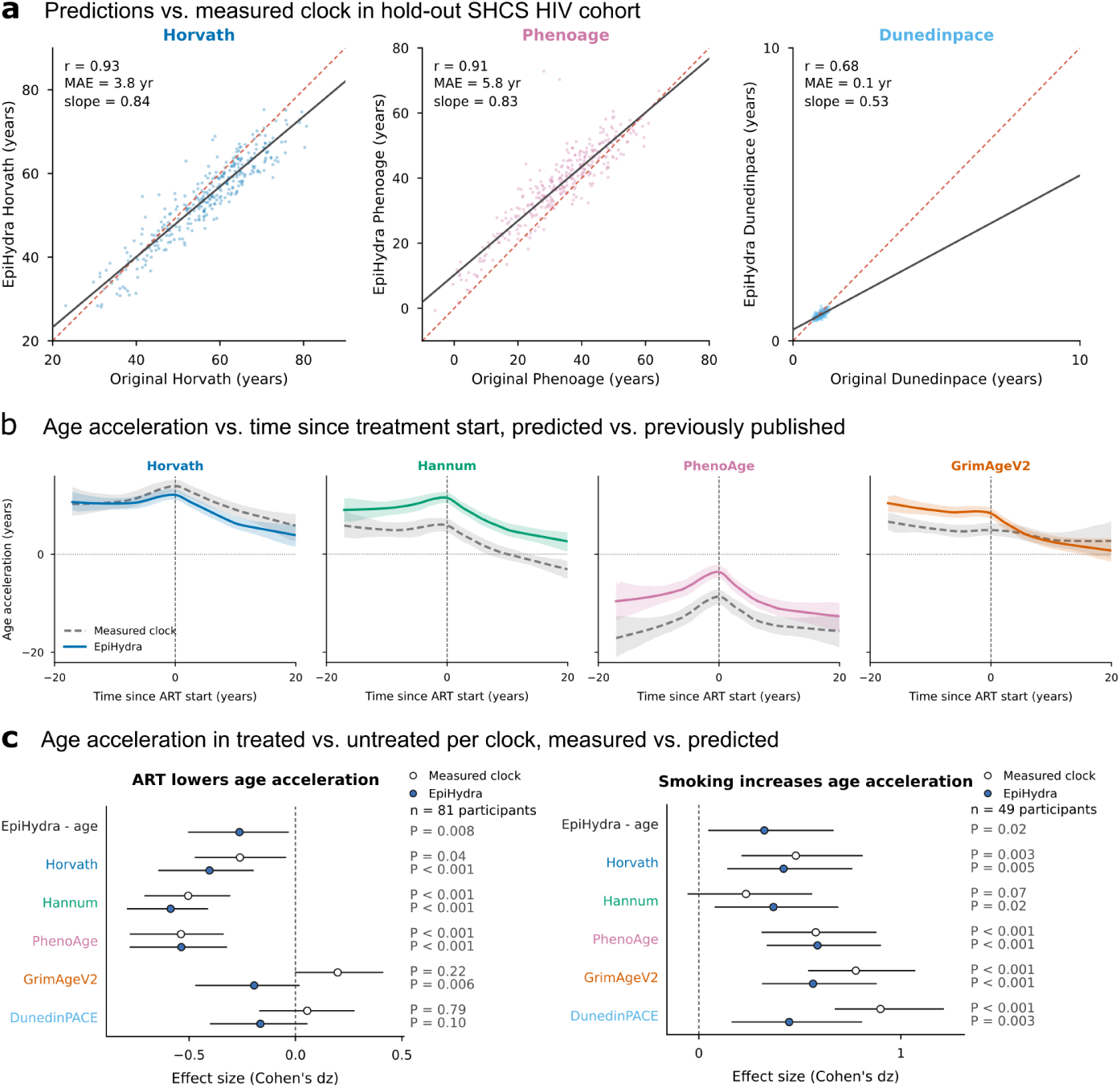
EpiHydra reproduces treatment-associated age deceleration in an independent HIV cohort. a, EpiHydra predictions versus the original Horvath, PhenoAge and DunedinPACE clocks in n = 324 held-out samples from 81 SHCS participants. b, EpiHydra recaptures changes in epigenetic age acceleration after HIV treatment start, shown for the measured clock and EpiHydra; shading is the 95% confidence interval. c, Age acceleration in treated versus untreated samples (n = 81 participants) and in smokers versus non-smokers (n = 49 participants) for each clock, estimated by the original clocks and by EpiHydra. Points are Cohen’s dz with 95% confidence intervals and p-values are from two-sided Wilcoxon signed-rank tests, with Benjamini–Hochberg adjustment across the comparisons for each set of clocks.

EpiHydra also reproduces the longitudinal findings of the original SHCS study, which demonstrated that epigenetic age acceleration increases prior to treatment initiation and decreases following viral load suppression ^19^. As shown in Figure 5b, EpiHydra captures the same clinical directionality as the original linear clock implementations across all clocks (DunedinPACE was not calculated in the original study), with age acceleration trajectories that closely track those previously published.

Paired comparison of untreated and treated samples further demonstrates that epigenetic age acceleration is reduced once successful HIV treatment is achieved (Figure 5c, Supplementary Table 1). EpiHydra reproduces this effect across all four ageing-based clocks with comparable effect sizes to the original implementations. Notably, the EpiHydra - Horvath clock achieves stronger within-pair significance than the original linear clock (*P <* 0.001 vs. *P* = 0.04), suggesting that EpiHydra better resolves individual longitudinal trajectories without inflating effect sizes or introducing spurious associations.

The EpiHydra - GrimAge clock does capture a statistically significant decrease in epigenetic age acceleration that the original GrimAge misses, although with a smaller effect size than the other EpiHydra clocks. One explanation is that EpiHydra - GrimAge must reconstruct chronological age from methylation, so this signal is carried by CpGs that the original implementation does not require, as it receives chronological age directly as a feature. Further, neither the EpiHydra - DunedinPACE nor the original DunedinPACE detects this association, which suggests that the effect is not linked to the pace of ageing.

Paired comparison of smoking and non-smoking samples demonstrates that epigenetic age acceleration is increased for current smokers (Figure 5c, Supplementary Table 2). EpiHydra produces this signal across all clocks, with effect sizes that generally correspond to each clock’s sensitivity to smoking. For example, EpiHydra - GrimAge and EpiHydra - PhenoAge show the largest effects, similar to the original implementations. Further, as for Horvath in the treated versus untreated comparison, EpiHydra - Hannum shows a statistically significant association that the original clock missed, again showing better agreement with the other age-based clocks. Overall, these results highlight that EpiHydra captures distinct biological signals relevant to the clocks it was trained on and detects clinically meaningful changes in epigenetic ageing in an independent, non-public HIV cohort.

### Reliability across tissues

Figure 6 shows the performance of EpiHydra on a multi-tissue dataset (GSE213478) not seen during training. Performance varies considerably across tissues, which broadly reflects the proximity to EpiHydra’s blood-only training distribution (Supplementary Figures 1–2). In whole blood, EpiHydra achieves strong chronological age prediction (*ρ* = 0.96), as expected. In tissues closer to blood, such as kidney and lung, EpiHydra maintains comparable performance to the original Horvath clock. However, for tissues further from the training distribution, performance is poorer. In ovary, muscle, and testis, correlations with chronological age fall below 0.30 and predictions collapse towards the cohort mean, as shown in Figure 6b.

**Fig. 6:**
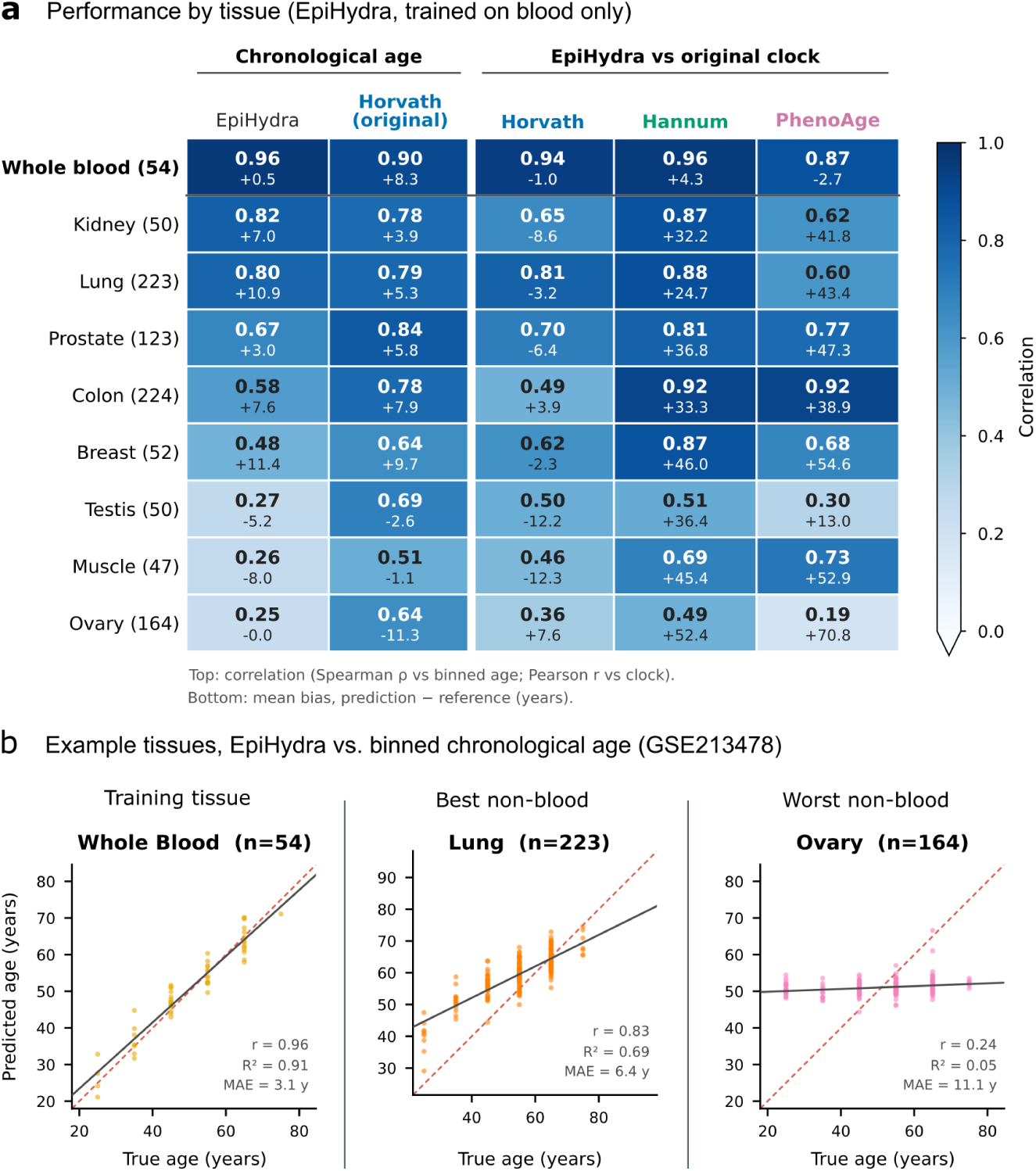
EpiHydra performance across different human tissues from held-out GSE213478. a, The two left columns show chronological age performance for EpiHydra and the original Horvath clock, measured as the Spearman correlation (*ρ*). The three right columns show agreement between the EpiHydra heads and the original Horvath, Hannum and PhenoAge clocks, measured as the Pearson correlation (r). b, EpiHydra-predicted age versus binned chronological age for whole blood, lung and ovary. In total, n = 987 independent tissue samples with samples per tissue shown in parentheses. Other clock results are shown in Supplementary Fig. 9.

Notably, Figure 6a shows high agreement between EpiHydra and Hannum across tissues, but this is misleading. The linear Hannum clock performs poorly outside blood, and EpiHydra simply replicates this limitation (Supplementary Figure 9). By contrast, Horvath was trained across multiple tissues and EpiHydra tracks it moderately well across tissues, suggesting that EpiHydra’s cross-tissue generalisation is dependent on the clock head it is paired with rather than the MethylGPT+LoRA backbone alone.

### CpG importance across clock implementations

Figure 7a shows that across the ageing-based EpiHydra heads, the top 150 most important CpGs are significantly enriched for CpGs from their respective original clock implementations, with 77–85% of these shared across heads. This indicates that EpiHydra uses the same core set of CpGs regardless of the prediction target for these clocks. This is further supported by Supplementary Figure 10, in which the top 150 CpGs account for over 50% of total absolute attribution. Figure 7b demonstrates this finding at the individual CpG level. The site cg16867657, which has the strongest known positive correlation with chronological age ^20^, ranks first in importance for all ageing-based clocks.

**Fig. 7:**
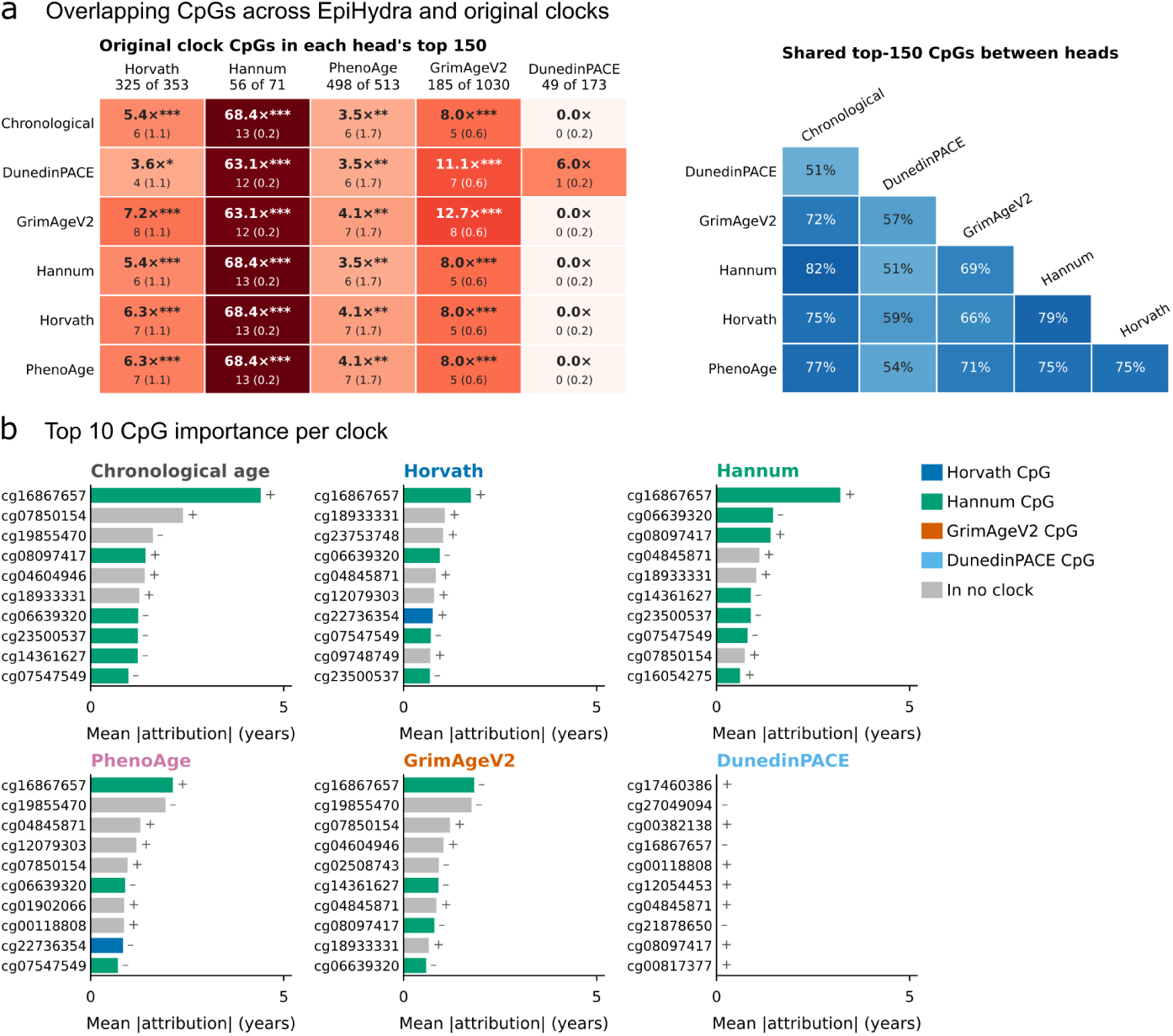
Age-based clock heads share a common core of age-informative CpGs that is enriched for original clock CpGs, whereas EpiHydra - DunedinPACE does not. a, Left: enrichment of each original clock’s CpGs among the 150 CpGs with the highest mean absolute attribution (years) for each EpiHydra head. Enrichment was tested with uncorrected one-sided hypergeometric tests: *∗ ∗ P <* 0.01, *∗ ∗ ∗P <* 0.001. Right: pairwise percentage overlap of the top-150 CpG sets between heads. b, The 10 CpGs with the highest attribution for chronological age and all clock heads.

DunedinPACE is the outlier with only 50% of CpGs shared and only one CpG shared in the EpiHydra version and the original DunedinPACE implementation. This suggests that EpiHydra has reconstructed the DunedinPACE EAC signature using a largely different set of CpGs than the original. Further, the fact it prioritises a distinct set of CpGs suggests that EpiHydra can adapt its most important features to the biological target of the clock head it is paired with.

## Discussion

The number and diversity of EACs has grown rapidly, and different clocks applied to the same clinical outcome frequently reach conflicting conclusions ^5^. These differences are often attributed to differences in training approaches, feature sets and target outcomes. However, disagreements between clocks are not necessarily biological. Technical factors, such as missing CpGs, can also cause significant disagreement between EACs ^5,11^. The field therefore faces three key challenges: selecting which EACs to use, implementing multiple EACs, and comparing and interpreting clinical outcomes across them.

In this study, we present EpiHydra, a unified solution for multi-clock epigenetic age estimation. From a single ageing representation, it produces predictions for multiple EACs using the same set of CpGs. Moreover, we show EpiHydra retains the biological diversity of individual clocks while improving the agreement between them by reducing technical noise and limiting the effect of missingness.

EpiHydra shows strong agreement across clock implementations and longitudinal samples, improving upon the consistency of existing linear clock estimates. In a non-public independent cohort from the SHCS, EpiHydra recaptured the established biological signal of reduced epigenetic age acceleration after successful HIV treatment, measured within individuals. It also recovered the known increase in age acceleration during periods of smoking in the same participants. Of particular note, EpiHydra detected two associations more strongly than the original linear clocks. It detected the treatment-associated decrease in age acceleration for Horvath (*P <* 0.001 vs. *P* = 0.04) and the smoking-associated increase for Hannum (*P* = 0.02 vs. *P* = 0.07). It did so without inflating effect sizes beyond the standard errors of the original implementations (Supplementary Tables 1 and 2). This gain in statistical power therefore reflects more consistent within-person trajectories rather than artificially amplified effects. Overall, these results demonstrate EpiHydra’s ability to resolve within-person longitudinal changes in multiple biological ageing outcomes.

This improved agreement is intuitive, considering that all EpiHydra clock heads share the same MethylGPT backbone and are trained on the same CpG set, but it is not agreement by design. The effect sizes and significance of each clock change across clinical outcomes. For example, EpiHydra - GrimAge shows a much larger increase in epigenetic age acceleration in smokers than EpiHydra - Horvath, whereas EpiHydra - Horvath shows a larger decrease upon successful HIV treatment, in both cases matching the original clock implementations. The clearest case is EpiHydra - DunedinPACE, which does not detect the treatment-associated decrease in age acceleration (*P* = 0.10) yet detects a strong association with the CD4/CD8 ratio (*P <* 0.001), matching the original implementation in both comparisons (Supplementary Figure 8). A head reading only a shared ageing signal would not be null in one comparison and significant in the other. This is shown mechanistically at the CpG level in Figure 7. The age-based heads draw on a shared core of important CpGs, whereas EpiHydra - DunedinPACE prioritises a largely different set, sharing only one CpG with the original DunedinPACE implementation. EpiHydra therefore distinguishes immune from ageing effects, and each head retains the biology specific to its target.

The use of a single shared backbone for multiple epigenetic clocks represents a new approach for the field. Current solutions for clock reliability either retrain each clock on principal components (PC clocks) derived from a common CpG set, distributing each clock’s weight across many correlated sites ^11^, or fine-tune independent models for each clock separately ^12,13^. EpiHydra instead adapts a single MethylGPT backbone for multiple clock targets simultaneously, addressing a key challenge in the field.

A further advantage of EpiHydra is its robustness to missing CpGs. Unlike current EACs, including PC clocks, which require missing CpGs to be imputed, EpiHydra uses a deep-learning masking strategy. Under random missingness it outperforms both linear and PC clock implementations at all levels, and under the more demanding systematic removal of high-variance probes it maintains its advantage up to approximately 40% missingness, while showing comparable reliability to PC-based clocks across technical replicates. Importantly, the manner in which EpiHydra fails is also more clinically transparent. Linear and PC clocks fail silently: their MAE plateaus as missingness increases, hiding the collapse of their predictions to the mean and a near-complete loss of individual-level signal (Figure 3, Supplementary Figures 5 and 6). EpiHydra, by contrast, continues to use the remaining CpGs until the signal is insufficient, at which point its error increases visibly. Systematic high-variance removal represents a deliberate worst case, as probe dropout between array versions and standard quality control filters tend to remove technically unreliable rather than biologically informative CpGs. Nevertheless, the silent failure of linear and PC clocks under even moderate missingness motivates the use of EpiHydra in clinical EAC settings, where missing data is common and knowing when a prediction has become unreliable is important.

Currently, EpiHydra has only been trained on blood and shown strong generalisation within this blood tissue distribution. However, the overall tissue generalisation results suggest a clear path for extending EpiHydra beyond blood. Since cross-tissue performance appears to be limited by the clock head rather than the backbone, pairing EpiHydra with a multi-tissue clock head and training on a diverse tissue dataset could unlock broader applicability. Future work should prioritise this direction, by retraining and validating both the independent heads and the EpiHydra backbone on diverse multi-tissue cohorts.

In summary, EpiHydra is a flexible tool for robust multi-clock epigenetic age estimation. A single ageing representation accurately emulates five established epigenetic clocks while preserving the phenotypic associations that distinguish them. Compared with linear and PC clock implementations, EpiHydra maintains superior performance under CpG missingness and comparable reliability across technical replicates. EpiHydra resolves within-person longitudinal changes more sensitively, detecting treatment- and smoking-associated effects that the original clocks miss in an independent HIV cohort. Therefore, EpiHydra is a unified solution to three significant challenges in the epigenetic ageing field: the volume of distinct EACs, technical noise from missing CpGs, and disagreements between independent clock estimates.

## Methods

### Data availability and processing

10 datasets sourced from the GEO were used during the training and testing of EpiHydra, consisting of 6 450K ^7,21–25^ and 4 EPIC v1^26–29^ array datasets. The training data comprised a subset of 7 of these datasets, totalling 8,948 samples split into training, validation, and test sets at a ratio of 70%/15%/15%. Note, technical replicates from GSE55763 were removed prior to training. Performance evaluation was performed on a single independent test set consisting of two held-out GEO cohorts — GSE84727 (450K) and GSE179325 (EPIC v1) — totalling 1,239 samples. Additionally, GSE213478, a multi-tissue EPIC dataset spanning nine tissue types, was used to assess the generalisability of EpiHydra beyond blood.

Since MethylGPT, which forms the backbone of EpiHydra, was itself trained on public data, no public GEO dataset can serve as a fully independent test set. We therefore additionally validated EpiHydra on a non-public dataset from the SHCS, comprising 81 people living with HIV each with four longitudinal measurements (324 samples in total), representing a fully blind evaluation. All datasets are summarised in Supplementary Table 3.

EpiHydra requires no feature preprocessing beyond the CpG *β*-values themselves. The MethylGPT backbone was pretrained directly on 49,156 *β*-values (see Supplementary Dataset 1), therefore, EpiHydra inherits this input format and can be applied without imputation, feature selection or rescaling ^12^. CpGs absent from a dataset are simply masked by the dataloading function in Python.

### EpiHydra architecture and training

The EpiHydra architecture consists of three main components: (1) MethylGPT ^12^, (2) LoRA ^15^, and (3) an attention layer ^30^ with MLP head. MethylGPT is a transformer-based ^30^ foundation model derived from the scGPT single-cell multi-omics architecture ^31^, trained on 154,063 independent public methylation samples ^12^. Two limitations of MethylGPT shaped the design and training of EpiHydra. First, MethylGPT was trained on public repositories, therefore it was likely trained on some or all of the same GEO datasets used to train and test EpiHydra. We address this by validating EpiHydra on the non-public SHCS dataset and demonstrating replication of a known clinical result. Second, MethylGPT was not originally trained for age prediction, though the authors note it can be adapted for this via fine-tuning ^12^. Our findings (Figure 2a) support this claim, where the fine-tuned LoRA architecture substantially outperforms MethylGPT alone. Nevertheless, even without fine-tuning, MethylGPT retains some age signal (chronological age MAE = 9.51 years versus *∼*15 years for mean prediction), which we exploited for a more stable training of the LoRA weights.

LoRA alters the learned context of MethylGPT by injecting small trainable networks into each frozen layer of MethylGPT. This enables fine-tuning of the model’s representations without modifying the original weights or substantially increasing parameter count (typically 1–3% additional parameters) ^15^. Training LoRA jointly with the attention + MLP head from scratch produced noisy predictions and non-convergence. We therefore adopted a two-stage approach. The attention + MLP head is first trained on the frozen MethylGPT backbone to learn an ageing signal, then LoRA weights are introduced and fine-tuned. This approach provided training stability, as the age-related gradients from the pre-trained head give LoRA a meaningful learning signal from the start. Full training hyperparameters, LoRA configuration, and head architecture are provided in Supplementary Table 4.

EpiHydra is trained to predict chronological age, with LoRA weights optimised in this context. Additional clock heads can then be attached, trained, and evaluated independently while the main EpiHydra backbone remains frozen, allowing EpiHydra to generalise to new EACs as they become available. Since the computational cost is dominated by the MethylGPT backbone, additional heads can be trained in parallel at low cost (Supplementary Figure 3). EpiHydra was built on the medium MethylGPT backbone and all model weights are available in the Zenodo release.

### Original clock implementations

The original Horvath ^6^, Hannum ^7^, and PhenoAge ^8^ clocks were implemented using weights downloaded directly from the original publications. Where clock CpGs were absent in a given sample, missing values were imputed using the median calculated across all training datasets. The PC clocks (PCHorvath, PCHannum, and PCPhenoAge) were implemented using the pyaging Python package ^2^, with missing values imputed using the same reference CpG values from the training set. All clock implementations are provided in the released GitHub repository and Zenodo archive (see Data sharing).

### Missingness tests

Missingness tests were performed by removing CpGs either at random or systematically in order of decreasing variance (calculated in the training set), at increasing proportions of each model’s input CpGs. For EpiHydra, removed CpGs were masked using the MethylGPT masking value (−1) ^12^. For the original and PC clocks, removed CpGs were set to missing and imputed using the training-set reference values described above. Because each model uses a different set and number of CpGs, removal was performed independently for each model.

Under random removal, results for the original and PC clocks are reported as the mean across 10 independent draws, so that metrics are not driven by a single favourable or unfavourable set of removed CpGs. For EpiHydra, an independent random mask was generated for each sample, so each estimate already averages over 1,239 distinct missingness patterns across the test set. This is analogous to bootstrapping where performance is evaluated across many random realisations of missingness rather than a single one. Systematic removal is deterministic, removing the same CpGs from every sample, so a single draw was used for all models.

### Interpretability analysis

CpG importance was measured using integrated gradients ^32^, which attributes each prediction to the individual input CpGs relative to a baseline input. In this case, the baseline input was the mean training-set *β*-value of each CpG. Attributions were expressed in years of predicted age and sum to the difference between the sample’s prediction and the baseline prediction. Masked CpGs received no attribution.

Attributions were computed for 100 randomly selected test samples. For each clock head, a CpG’s importance was defined as its mean absolute attribution across the samples in which it was observed. Because mean absolute attribution captures the magnitude of a CpG’s contribution but not its direction, a CpG can be important to two clock heads while influencing them in opposite directions. Overlap in important CpGs between heads therefore indicates that the heads draw on the same CpGs, not that they use them in the same way.

### Performance, statistical analyses, and evaluation

EpiHydra and all benchmark clocks were evaluated using three primary metrics: mean absolute error (MAE), Pearson correlation (*r*), and the coefficient of determination (*R*^2^), defined as follows:

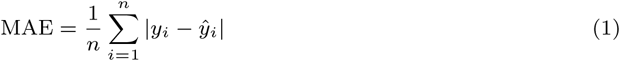

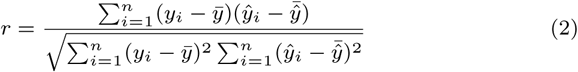

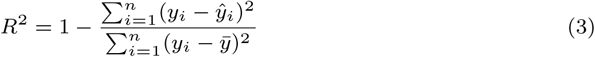

where *y_i_* is the true age of sample *i*, *ŷ_i_* is the predicted age, *ŷ* is the mean true age, and *n* is the number of samples. A large MAE indicates poor predictive accuracy, while a low Pearson correlation indicates that predictions do not track the true values. The coefficient of determination (*R*^2^) measures the proportion of variance in true age explained by the model, with *R*^2^ = 1 indicating perfect prediction and *R*^2^ = 0 indicating performance equivalent to predicting the mean.

To evaluate the application of EpiHydra to two clinical outcomes (HIV treatment and smoking), a two-sided Wilcoxon signed-rank test with Benjamini–Hochberg correction for multiple comparisons was applied. The signed-rank test was used to capture within-person effects, and the two-sided formulation allowed for epigenetic age acceleration to be either higher or lower in untreated compared to treated samples. Multiple testing correction was applied separately for the original clocks and EpiHydra clocks, as they were treated as independent sets of tests.

As the multi-tissue GEO dataset (GSE213478) provides only binned rather than continuous age values, Spearman’s *ρ* was used in place of Pearson’s *r* for EpiHydra and original linear Horvath evaluation in the tissue generalisation analysis (Figure 6). Spearman’s *ρ* is defined as:

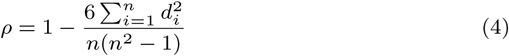

where *d_i_* is the difference between the ranks of *y_i_* and *ŷ_i_* for sample *i*, and *n* is the number of samples.

## Contributors

BR contributed to method development, study design, and analysis. All authors contributed to drafting, critical review and revision of the manuscript. JF had final responsibility for the decision to submit for publication.

## Data availability statement

All publicly available datasets used in this study can be accessed from the Gene Expression Omnibus (GEO) under the accession numbers listed in Supplementary Table 3. The processed versions used for training, testing and the multi-tissue analysis are available on Zenodo (doi:10.5281/zenodo.24833972), together with a publicly available HIV dataset that can be used in place of the SHCS data to validate the clinical application of EpiHydra. Individual participant data from the SHCS are not publicly available. SHCS individual participant data used in the study can be made available for investigators upon agreement with the SHCS and subsequent request to the corresponding author.

## Code availability

All code used to train and evaluate EpiHydra and the benchmark clocks is available on GitHub (https://github.com/Barry8197/EpiHydra). Trained model weights are available on Zenodo (doi:10.5281/zenodo.24833972).

## Ethics and inclusion

The SHCS, from which all participant data and biological samples were obtained, is approved by the ethics committees of its participating institutions (BASEC-Nr. 2023-02080), and all participants provided written informed consent. Participants were recruited through the SHCS, with clinical data and biological samples collected under its approved study protocol.

## Acknowledgements

The authors acknowledge the effort and commitment of SHCS participants, SHCS investigators, study nurses, laboratory personnel, and administrative assistance by the SHCS coordination and data centre.

## References

1. Olga Chervova, Kseniia Panteleeva, Elizabeth Chernysheva, Tyas Arum Widayati, Žan Florjanic Baronik, Natálie Hrbková, Jadesada Louis Schneider, Martin Bobak, Stephan Beck, and Vitaly Voloshin. Breaking new ground on human health and well-being with epigenetic clocks: A systematic review and meta-analysis of epigenetic age acceleration associations. Ageing Research Reviews, 102:102552, December 2024. ISSN 1568-1637. doi: 10.1016/j.arr.2024.102552. URL https://www.sciencedirect.com/science/article/pii/S1568163724003702.

2. Lucas Paulo de Lima Camillo. pyaging: a Python-based compendium of GPU-optimized aging clocks. Bioinformatics, 40(4):btae200, April 2024. ISSN 1367-4811. doi: 10.1093/bioinformatics/btae200. URL 10.1093/bioinformatics/btae200.

3. Dolors Pelegí-Sisó, Paula de Prado, Justiina Ronkainen, Mariona Bustamante, and Juan R González. methylclock: a Bioconductor package to estimate DNA methylation age. Bioinformatics, 37(12):1759–1760, June 2021. ISSN 1367-4803. doi: 10.1093/bioinformatics/btaa825. URL 10.1093/bioinformatics/btaa825.

4. Zuyun Liu, Diana Leung, Kyra Thrush, Wei Zhao, Scott Ratliff, Toshiko Tanaka, Lauren L. Schmitz, Jennifer A. Smith, Luigi Ferrucci, and Morgan E. Levine. Underlying features of epigenetic aging clocks in vivo and in vitro. Aging Cell, 19(10):e13229, 2020. ISSN 1474-9726. doi: 10.1111/acel.13229. URL https://onlinelibrary.wiley.com/doi/abs/10.1111/acel.13229.

5. Daniel S. Borrus, Raghav Sehgal, Jenel Fraij Armstrong, Jessica Kasamoto, John Gonzalez, and Albert Higgins-Chen. When to Trust Epigenetic Clocks: Avoiding False Positives in Aging Interventions. Aging Cell, 25(10):e70756, 2026. ISSN 1474-9726. doi: 10.1111/acel.70756. URL https://onlinelibrary.wiley.com/doi/abs/10.1111/acel.70756.

6. Steve Horvath. DNA methylation age of human tissues and cell types. Genome Biology, 14(10):3156, December 2013. ISSN 1474-760X. doi: 10.1186/ gb-2013-14-10-r115. URL 10.1186/gb-2013-14-10-r115.

7. Gregory Hannum, Justin Guinney, Ling Zhao, Li Zhang, Guy Hughes, SriniVas Sadda, Brandy Klotzle, Marina Bibikova, Jian-Bing Fan, Yuan Gao, Rob Deconde, Menzies Chen, Indika Rajapakse, Stephen Friend, Trey Ideker, and Kang Zhang. Genome-wide Methylation Profiles Reveal Quantitative Views of Human Aging Rates. Molecular cell, 49(2):359–367, January 2013. ISSN 1097-2765. doi: 10.1016/j.molcel.2012.10.016. URL https://pmc.ncbi.nlm.nih.gov/articles/PMC3780611/.

8. Morgan E. Levine, Ake T. Lu, Austin Quach, Brian H. Chen, Themistocles L. Assimes, Stefania Bandinelli, Lifang Hou, Andrea A. Baccarelli, James D. Stewart, Yun Li, Eric A. Whitsel, James G Wilson, Alex P Reiner, Abraham Aviv, Kurt Lohman, Yongmei Liu, Luigi Ferrucci, and Steve Horvath. An epigenetic biomarker of aging for lifespan and healthspan. Aging (Albany NY), 10(4):573–591, April 2018. ISSN 1945-4589. doi: 10.18632/aging.101414. URL https://pmc.ncbi.nlm.nih.gov/articles/PMC5940111/.

9. Ake T. Lu, Alexandra M. Binder, Joshua Zhang, Qi Yan, Alex P. Reiner, Simon R. Cox, Janie Corley, Sarah E. Harris, Pei-Lun Kuo, Ann Z. Moore, Stefania Bandinelli, James D. Stewart, Cuicui Wang, Elissa J. Hamlat, Elissa S. Epel, Joel D. Schwartz, Eric A. Whitsel, Adolfo Correa, Luigi Ferrucci, Riccardo E. Marioni, and Steve Horvath. DNA methylation GrimAge version 2. Aging, 14 (23):9484–9549, December 2022. ISSN 1945-4589. doi: 10.18632/aging.204434.

10. Peter D. Fransquet, Jo Wrigglesworth, Robyn L. Woods, Michael E. Ernst, and Joanne Ryan. The epigenetic clock as a predictor of disease and mortality risk: a systematic review and meta-analysis. Clinical Epigenetics, 11(1):62, April 2019. ISSN 1868-7083. doi: 10.1186/s13148-019-0656-7. URL 10.1186/s13148-019-0656-7.

11. Albert T. Higgins-Chen, Kyra L. Thrush, Yunzhang Wang, Christopher J. Minteer, Pei-Lun Kuo, Meng Wang, Peter Niimi, Gabriel Sturm, Jue Lin, Ann Zenobia Moore, Stefania Bandinelli, Christiaan H. Vinkers, Eric Vermetten, Bart P. F. Rutten, Elbert Geuze, Cynthia Okhuijsen-Pfeifer, Marte Z. van der Horst, Stefanie Schreiter, Stefan Gutwinski, Jurjen J. Luykx, Martin Picard, Luigi Ferrucci, Eileen M. Crimmins, Marco P. Boks, Sara Hagg, Tina T. Hu-Seliger, and Morgan E. Levine. A computational solution for bolstering reliability of epigenetic clocks: implications for clinical trials and longitudinal tracking. Nature Aging, 2 (7):644–661, July 2022. ISSN 2662-8465. doi: 10.1038/s43587-022-00248-2. URL https://www.nature.com/articles/s43587-022-00248-2.

12. Kejun Ying, Jinyeop Song, Haotian Cui, Yikun Zhang, Siyuan Li, Xingyu Chen, Hanna Liu, Alec Eames, Daniel L. McCartney, Riccardo E. Marioni, Jesse R. Poganik, Mahdi Moqri, Bo Wang, and Vadim N. Gladyshev. MethylGPT: a foundation model for the DNA methylome, November 2024. URL https://www.biorxiv.org/content/10.1101/2024.10.30.621013v2. Pages: 2024.10.30.621013 Section: New Results.

13. Lucas Paulo de Lima Camillo, Raghav Sehgal, Jenel Armstrong, Albert T. Higgins-Chen, Steve Horvath, and Bo Wang. CpGPT: a Foundation Model for DNA Methylation, October 2024. URL https://www.biorxiv.org/content/10.1101/2024.10.24.619766v1. Pages: 2024.10.24.619766 Section: New Results.

14. Daniel W Belsky, Avshalom Caspi, David L Corcoran, Karen Sugden, Richie Poulton, Louise Arseneault, Andrea Baccarelli, Kartik Chamarti, Xu Gao, Eilis Hannon, Hona Lee Harrington, Renate Houts, Meeraj Kothari, Dayoon Kwon, Jonathan Mill, Joel Schwartz, Pantel Vokonas, Cuicui Wang, Benjamin S Williams, and Terrie E Moffitt. DunedinPACE, a DNA methylation biomarker of the pace of aging. eLife, 11:e73420, January 2022. ISSN 2050-084X. doi: 10.7554/eLife.73420. URL 10.7554/eLife.73420.

15. Edward J. Hu, Yelong Shen, Phillip Wallis, Zeyuan Allen-Zhu, Yuanzhi Li, Shean Wang, Lu Wang, and Weizhu Chen. LoRA: Low-Rank Adaptation of Large Language Models, October 2021. URL http://arxiv.org/abs/2106.09685. arXiv:2106.09685 [cs.CL].

16. Steve Horvath and Andrew J. Levine. HIV-1 Infection Accelerates Age According to the Epigenetic Clock. The Journal of Infectious Diseases, 212(10):1563–1573, November 2015. ISSN 0022-1899. doi: 10.1093/infdis/jiv277. URL 10.1093/infdis/jiv277.

17. Andrew M. Gross, Philipp A. Jaeger, Jason F. Kreisberg, Katherine Licon, Kristen L. Jepsen, Mahdieh Khosroheidari, Brenda M. Morsey, Susan Swindells, Hui Shen, Cherie T. Ng, Ken Flagg, Daniel Chen, Kang Zhang, Howard S. Fox, and Trey Ideker. Methylome-wide Analysis of Chronic HIV Infection Reveals Five-Year Increase in Biological Age and Epigenetic Targeting of HLA. Molecular Cell, 62(2):157–168, April 2016. ISSN 1097-2765. doi: 10.1016/j.molcel.2016.03.019. URL https://www.sciencedirect.com/science/article/pii/S1097276516300028.

18. Andrés Esteban-Cantos, Javier Rodríguez-Centeno, Pilar Barruz, Belén Alejos, Gabriel Saiz-Medrano, Julián Nevado, Artur Martin, Francisco Gayá, Rosa De Miguel, Jose I Bernardino, Rocío Montejano, Beatriz Mena-Garay, Julen Cadiñanos, Eric Florence, Fiona Mulcahy, Denes Banhegyi, Andrea Antinori, Anton Pozniak, Cédrick Wallet, François Raffi, Berta Rodés, and Jose R Arribas. Epigenetic age acceleration changes 2 years after antiretroviral therapy initiation in adults with HIV: a substudy of the NEAT001/ANRS143 randomised trial. The Lancet HIV, 8(4):e197–e205, April 2021. ISSN 2352-3018. doi: 10.1016/S2352-3018(21)00006-0. URL https://www.sciencedirect.com/science/article/pii/S2352301821000060.

19. Isabella C. Schoepf, Andrés Esteban-Cantos, Christian W. Thorball, Berta Rodés, Peter Reiss, Javier Rodríguez-Centeno, Carlotta Riebensahm, Dominique L. Braun, Catia Marzolini, Marco Seneghini, Enos Bernasconi, Matthias Cavassini, Hélène Buvelot, Maria Christine Thurnheer, Roger D. Kouyos, Jacques Fellay, Huldrych F. Günthard, José R. Arribas, Bruno Ledergerber, and Philip E. Tarr. Epigenetic ageing accelerates before antiretroviral therapy and decelerates after viral suppression in people with HIV in Switzerland: a longitudinal study over 17 years. The Lancet Healthy Longevity, 4(5):e211–e218, May 2023. ISSN 2666-7568. doi: 10.1016/S2666-7568(23)00037-5. URL https://www.thelancet.com/journals/lanhl/article/PIIS2666-7568(23)00037-5/fulltext.

20. Asa Johansson, Stefan Enroth, and Ulf Gyllensten. Continuous Aging of the Human DNA Methylome Throughout the Human Lifespan. PLOS ONE, 8(6):e67378, June 2013. ISSN 1932-6203. doi: 10.1371/journal.pone.0067378. URL https://journals.plos.org/plosone/article?id=10.1371/journal.pone.0067378.

21. Benjamin Lehne, Alexander W. Drong, Marie Loh, Weihua Zhang, William R. Scott, Sian-Tsung Tan, Uzma Afzal, James Scott, Marjo-Riitta Jarvelin, Paul Elliott, Mark I. McCarthy, Jaspal S. Kooner, and John C. Chambers. A coherent approach for analysis of the Illumina HumanMethylation450 BeadChip improves data quality and performance in epigenome-wide association studies. Genome Biology, 16(1):37, February 2015. ISSN 1474-760X. doi: 10.1186/s13059-015-0600-x.

22. Yu-Hsuan Chuang, Kimberly C. Paul, Jeff M. Bronstein, Yvette Bordelon, Steve Horvath, and Beate Ritz. Parkinson’s disease is associated with DNA methylation levels in human blood and saliva. Genome Medicine, 9(1):76, August 2017. ISSN 1756-994X. doi: 10.1186/s13073-017-0466-5.

23. Minjung Kho, Wei Zhao, Scott M. Ratliff, Farah Ammous, Thomas H. Mosley, Lulu Shang, Sharon L. R. Kardia, Xiang Zhou, and Jennifer A. Smith. Epigenetic loci for blood pressure are associated with hypertensive target organ damage in older African Americans from the genetic epidemiology network of Arteriopathy (GENOA) study. BMC medical genomics, 13(1):131, September 2020. ISSN 1755-8794. doi: 10.1186/s12920-020-00791-0.

24. Yun Liu, Martin J. Aryee, Leonid Padyukov, M. Daniele Fallin, Espen Hesselberg, Arni Runarsson, Lovisa Reinius, Nathalie Acevedo, Margaret Taub, Marcus Ronninger, Klementy Shchetynsky, Annika Scheynius, Juha Kere, Lars Alfredsson, Lars Klareskog, Tomas J. Ekstrom, and Andrew P. Feinberg. Epigenome-wide association data implicate DNA methylation as an intermediary of genetic risk in rheumatoid arthritis. Nature Biotechnology, 31(2):142–147, February 2013. ISSN 1546-1696. doi: 10.1038/nbt.2487.

25. Eilis Hannon, Emma Dempster, Joana Viana, Joe Burrage, Adam R. Smith, Ruby Macdonald, David St Clair, Colette Mustard, Gerome Breen, Sebastian Therman, Jaakko Kaprio, Timothea Toulopoulou, Hilleke E. Hulshoff Pol, Marc M. Bohlken, Rene S. Kahn, Igor Nenadic, Christina M. Hultman, Robin M. Murray, David A. Collier, Nick Bass, Hugh Gurling, Andrew McQuillin, Leonard Schalkwyk, and Jonathan Mill. An integrated genetic-epigenetic analysis of schizophrenia: evidence for co-localization of genetic associations and differential DNA methylation. Genome Biology, 17(1):176, August 2016. ISSN 1474-760X. doi: 10.1186/s13059-016-1041-x.

26. Nan Song, Chia-Wei Hsu, Haitao Pan, Yinan Zheng, Lifang Hou, Jin-Ah Sim, Zhenghong Li, Heather Mulder, John Easton, Emily Walker, Geoffrey Neale, Carmen L. Wilson, Kirsten K. Ness, Kevin R. Krull, Deo Kumar Srivastava, Yutaka Yasui, Jinghui Zhang, Melissa M. Hudson, Leslie L. Robison, I.-Chan Huang, and Zhaoming Wang. Persistent variations of blood DNA methylation associated with treatment exposures and risk for cardiometabolic outcomes in long-term survivors of childhood cancer in the St. Jude Lifetime Cohort. Genome Medicine, 13(1):53, April 2021. ISSN 1756-994X. doi: 10.1186/s13073-021-00875-1.

27. Lulu Shang, Wei Zhao, Yi Zhe Wang, Zheng Li, Jerome J. Choi, Minjung Kho, Thomas H. Mosley, Sharon L. R. Kardia, Jennifer A. Smith, and Xiang Zhou. meQTL mapping in the GENOA study reveals genetic determinants of DNA methylation in African Americans. Nature Communications, 14(1):2711, May 2023. ISSN 2041-1723. doi: 10.1038/s41467-023-37961-4.

28. Guillermo Barturen, Elena Carnero-Montoro, Manuel Martínez-Bueno, Silvia Rojo-Rello, Beatriz Sobrino, Óscar Porras-Perales, Clara Alcántara-Domínguez, David Bernardo, and Marta E. Alarcón-Riquelme. Whole blood DNA methylation analysis reveals respiratory environmental traits involved in COVID-19 severity following SARS-CoV-2 infection. Nature Communications, 13(1):4597, August 2022. ISSN 2041-1723. doi: 10.1038/s41467-022-32357-2.

29. Meritxell Oliva, Kathryn Demanelis, Yihao Lu, Meytal Chernoff, Farzana Jasmine, Habibul Ahsan, Muhammad G. Kibriya, Lin S. Chen, and Brandon L. Pierce. DNA methylation QTL mapping across diverse human tissues provides molecular links between genetic variation and complex traits. Nature Genetics, 55(1):112–122, January 2023. ISSN 1546-1718. doi: 10.1038/s41588-022-01248-z.

30. Ashish Vaswani, Noam Shazeer, Niki Parmar, Jakob Uszkoreit, Llion Jones, Aidan N. Gomez, Lukasz Kaiser, and Illia Polosukhin. Attention Is All You Need, June 2017. URL https://arxiv.org/abs/1706.03762v7.

31. Haotian Cui, Chloe Wang, Hassaan Maan, Kuan Pang, Fengning Luo, Nan Duan, and Bo Wang. scGPT: toward building a foundation model for single-cell multi-omics using generative AI. Nature Methods, 21(8):1470–1480, August 2024. ISSN 1548-7105. doi: 10.1038/s41592-024-02201-0. URL https://www.nature.com/articles/s41592-024-02201-0.

32. Mukund Sundararajan, Ankur Taly, and Qiqi Yan. Axiomatic Attribution for Deep Networks, March 2017. URL https://arxiv.org/abs/1703.01365v2.

