## Supplementary for "EpiHydra: Robust Multi-Clock Epigenetic Age Estimation via Foundation Model Adaptation"

#### 1 Supplementary Figures

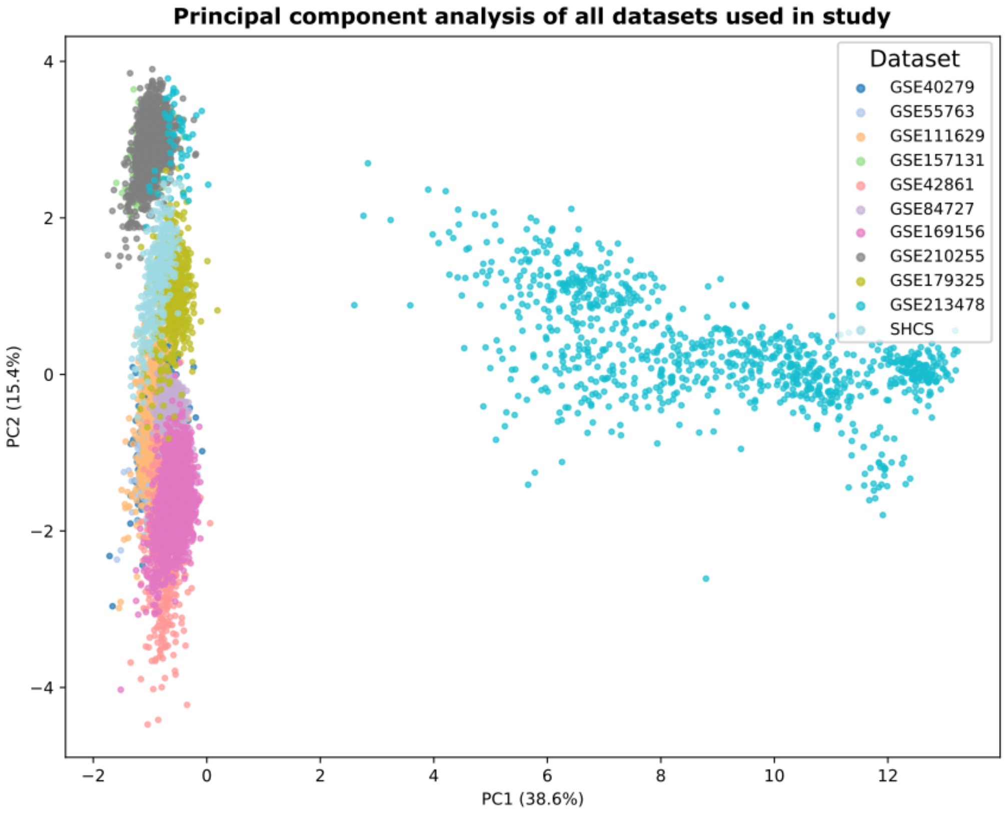


Figure 1: **Principal component analysis of all datasets used in the study.** PCA of methylation $\beta$-values at the 49,156 input CpGs. Each point is one sample, coloured by dataset. Blood datasets, including SHCS, overlap, whereas the multi-tissue dataset GSE213478 separates along PC1.

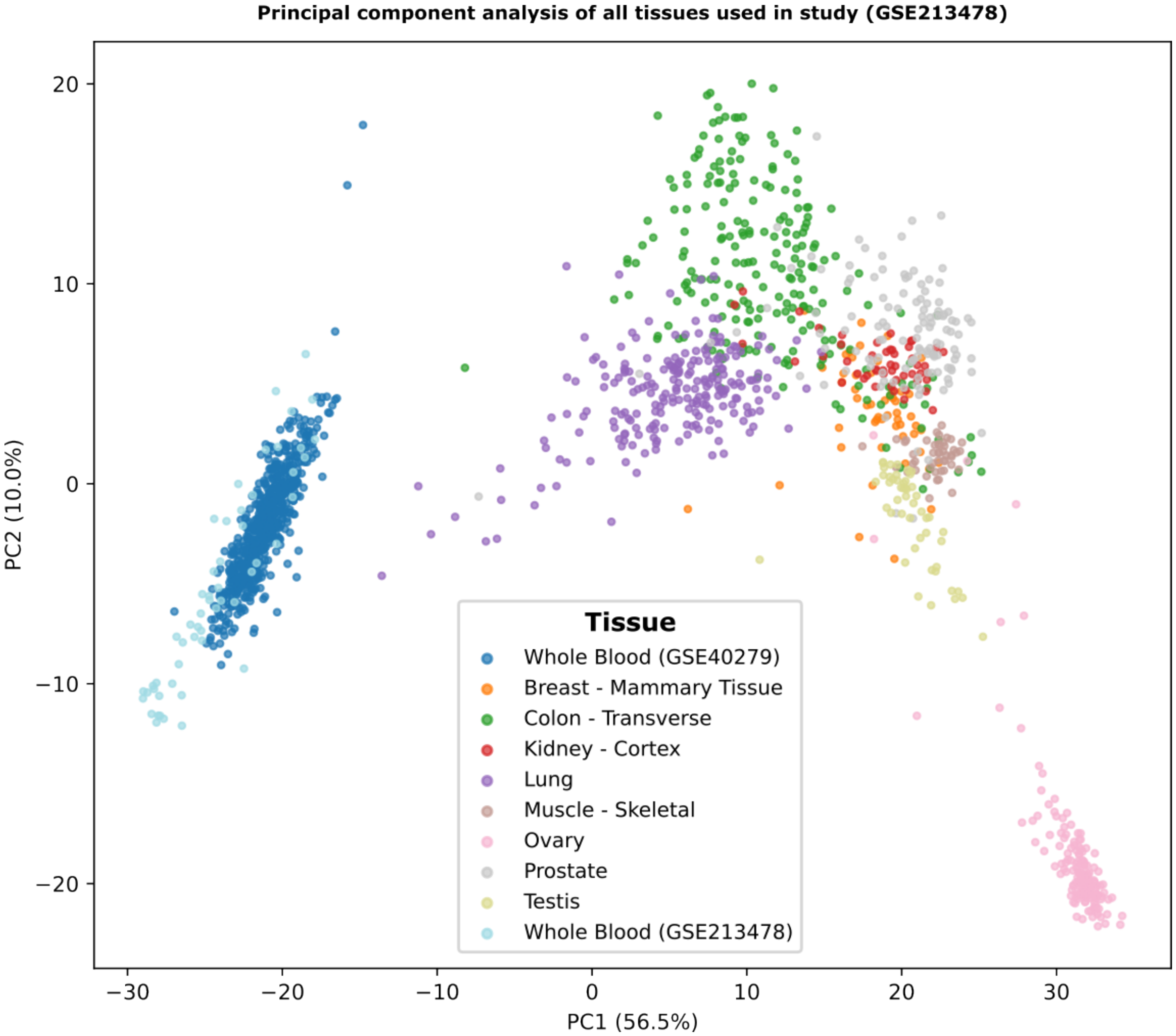


Figure 2: **Principal component analysis of tissues in GSE213478.** PCA of the GSE213478 tissues together with whole blood from GSE40279. Each point is one sample, coloured by tissue.

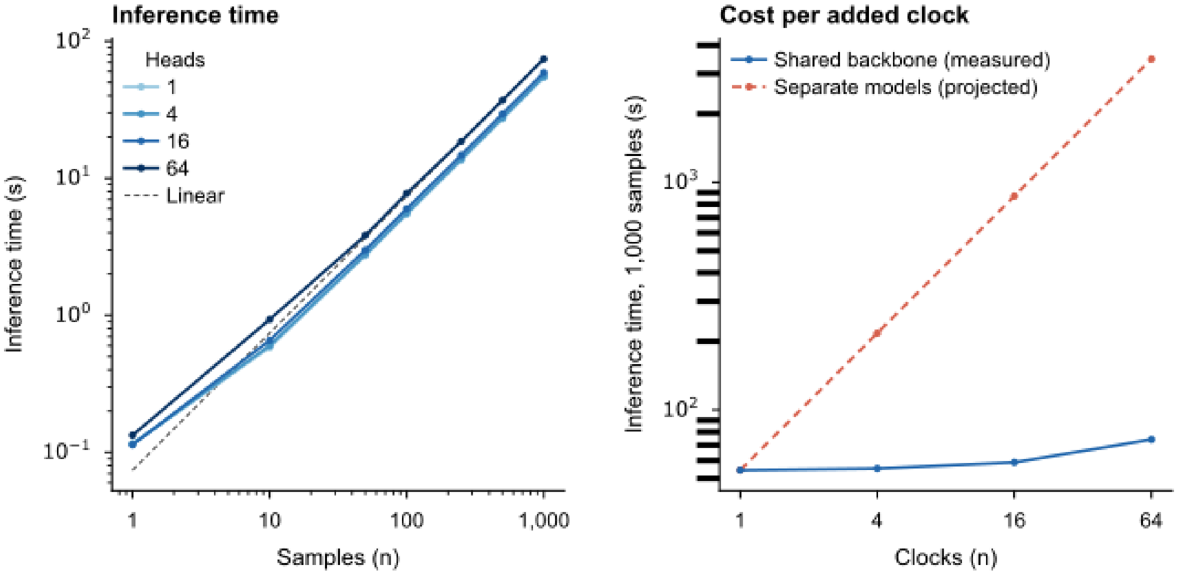


Figure 3: **Computational cost of adding clocks to EpiHydra.** a, Inference time versus number of samples for models with 1, 4, 16 and 64 heads. b, Inference time for 1,000 samples versus number of clocks, measured for EpiHydra's shared backbone and projected for separate single-clock models.

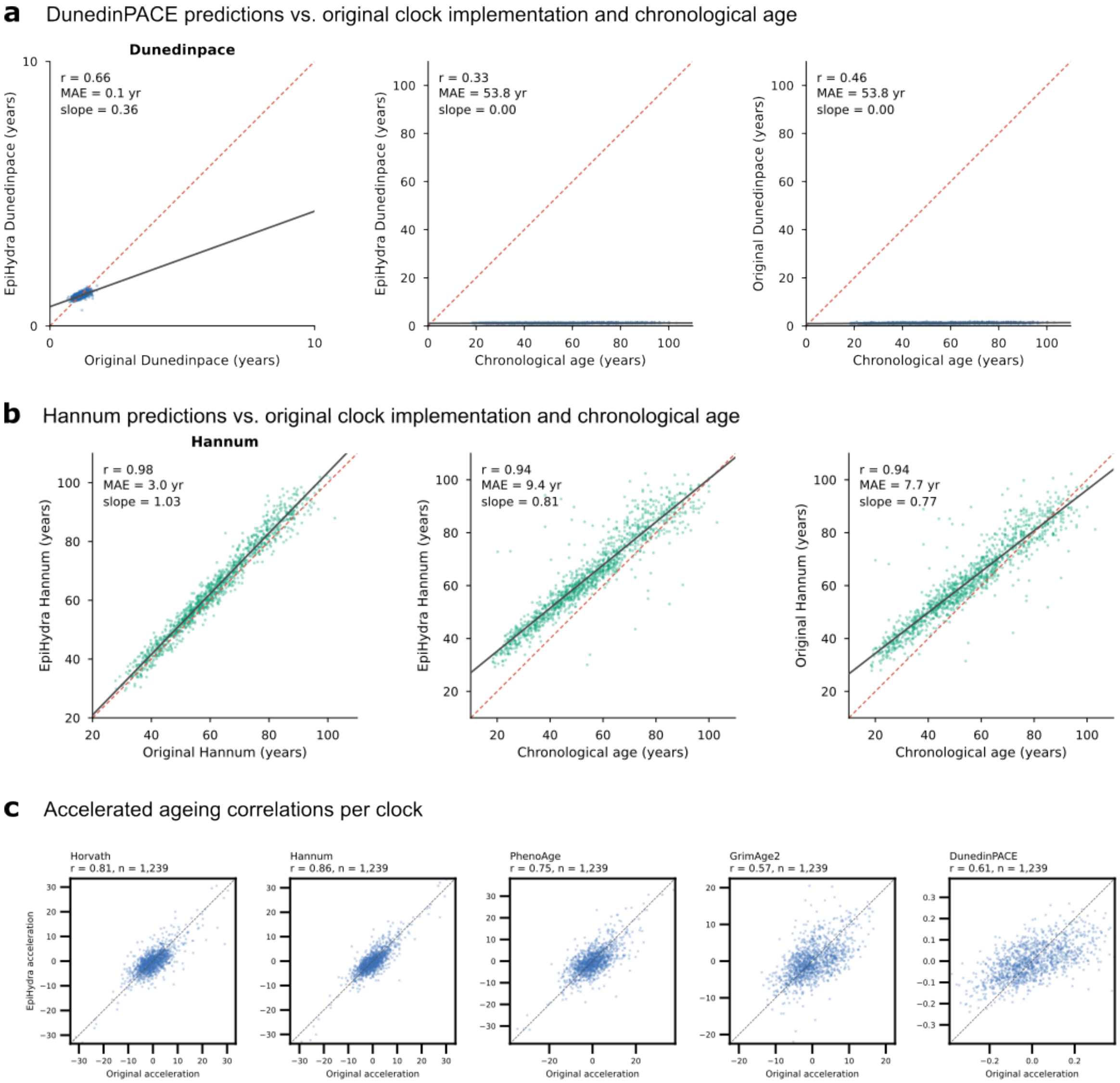


Figure 4: **EpiHydra predictions for DunedinPACE and Hannum, and recovery of age acceleration across all five clocks.** a, EpiHydra - DunedinPACE versus the original DunedinPACE clock computed on complete data (left), EpiHydra - DunedinPACE versus chronological age (centre), and the original DunedinPACE clock versus chronological age (right). b, As in a, for Hannum. In a and b the solid line is the ordinary least-squares fit and the dashed line is $y = x$. c, EpiHydra-estimated versus original age acceleration for each clock, where age acceleration is the residual of the clock estimate regressed on chronological age. The dashed line is $y = x$. Note that DunedinPACE is reported in pace units rather than years, so its axes differ in scale from the other clocks. For a–c, n = 1,239 independent samples from the held-out test set.

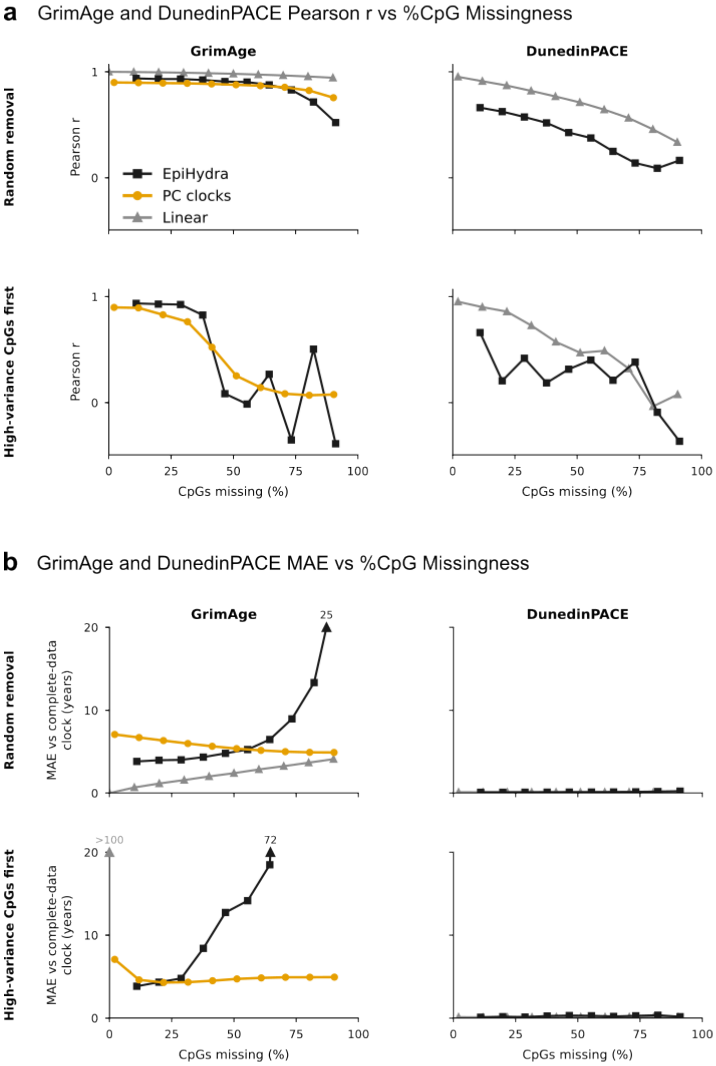


Figure 5: **Robustness of EpiHydra - GrimAge and EpiHydra - DunedinPACE to missing CpGs.** a, Pearson correlation with the corresponding original linear clock computed on complete data, under random removal (top) and under removal of high-variance CpGs first (bottom). b, As in a, for MAE. Points show the mean across 10 draws for PC and linear clocks, and independent per-sample random masks for EpiHydra; arrows mark values beyond the axis limit, annotated with their value. No PC implementation of DunedinPACE exists, so only EpiHydra and the original linear clock are shown for that clock. Because the original GrimAge takes chronological age as a direct input, its predictions collapse towards this term as CpGs are removed, so its apparent robustness reflects the retained age input rather than retained methylation signal. n = 1,239 independent samples from the held-out test set.

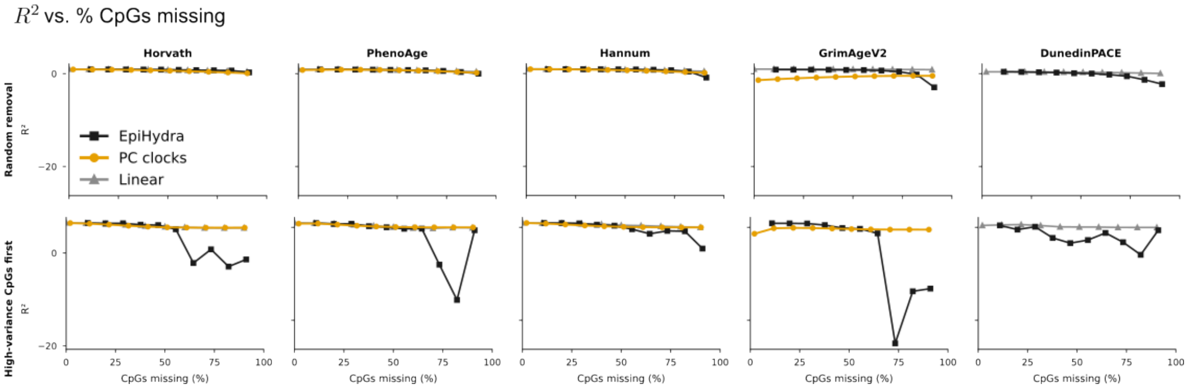


Figure 6: **Model robustness to missing CpG data across epigenetic clocks.** EpiHydra maintains higher $R^2$ than competing methods under random missingness, and comparable performance when high-variance CpGs are removed preferentially up to 40%.

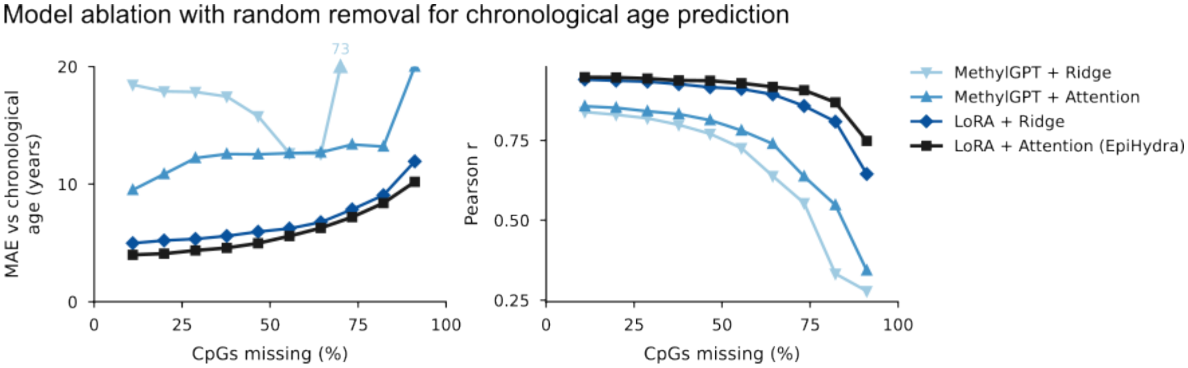


Figure 7: **Ablation of model components under CpG missingness.** Ablation of model components for chronological age prediction under random CpG removal demonstrates that LoRA with an attention head is the optimal configuration.

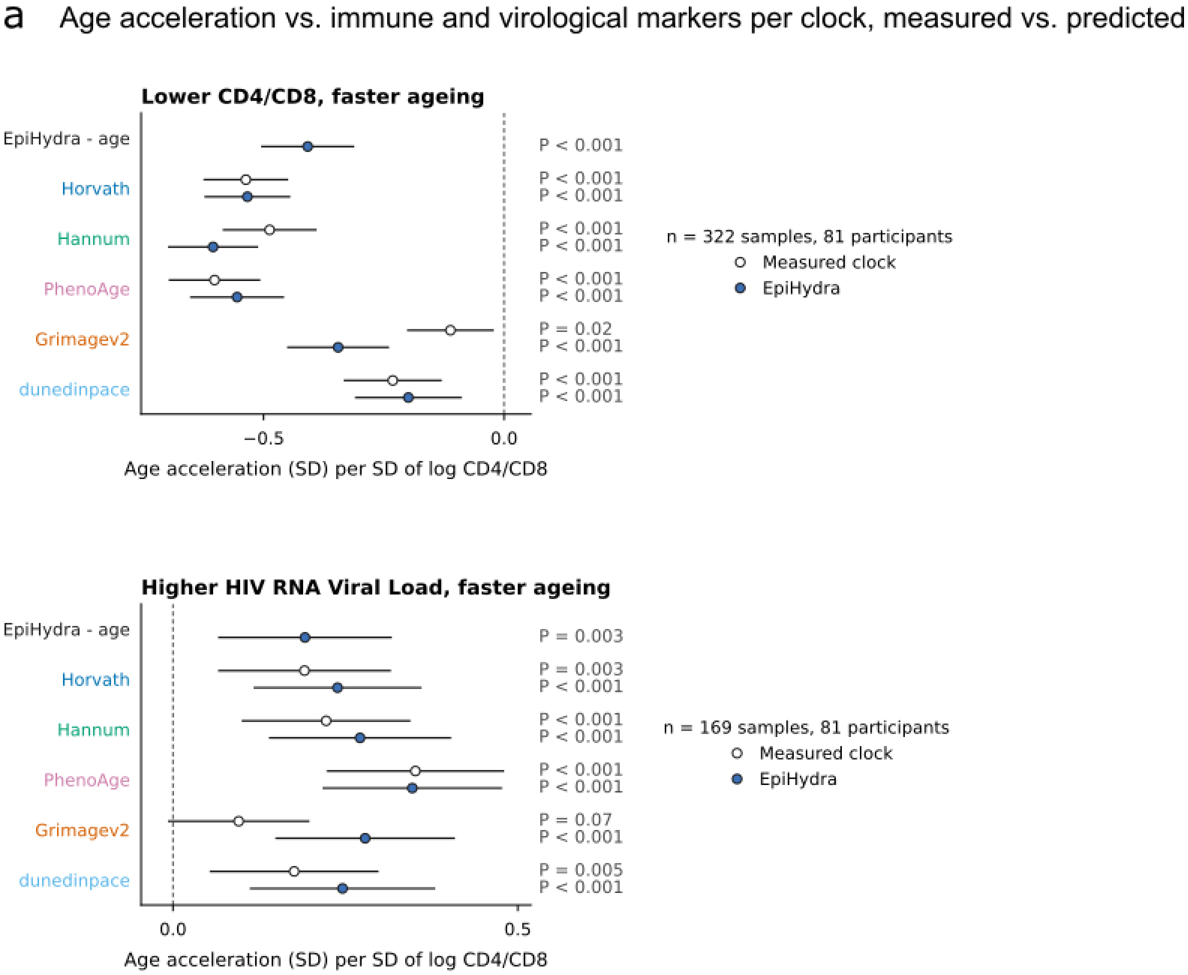



Figure 8: **Epigenetic age acceleration tracks immune and virological markers in the SHCS cohort.** **a**, Association between age acceleration and the CD4/CD8 ratio for each clock, for the original clocks (open circles) and EpiHydra (filled circles); n = 322 samples from 81 participants. **b**, As in **a**, for HIV RNA viral load; n = 169 samples. Points are standardised effect sizes with 95% confidence intervals, and $p$ values are from two-sided Wilcoxon signed-rank tests with Benjamini–Hochberg adjustment.

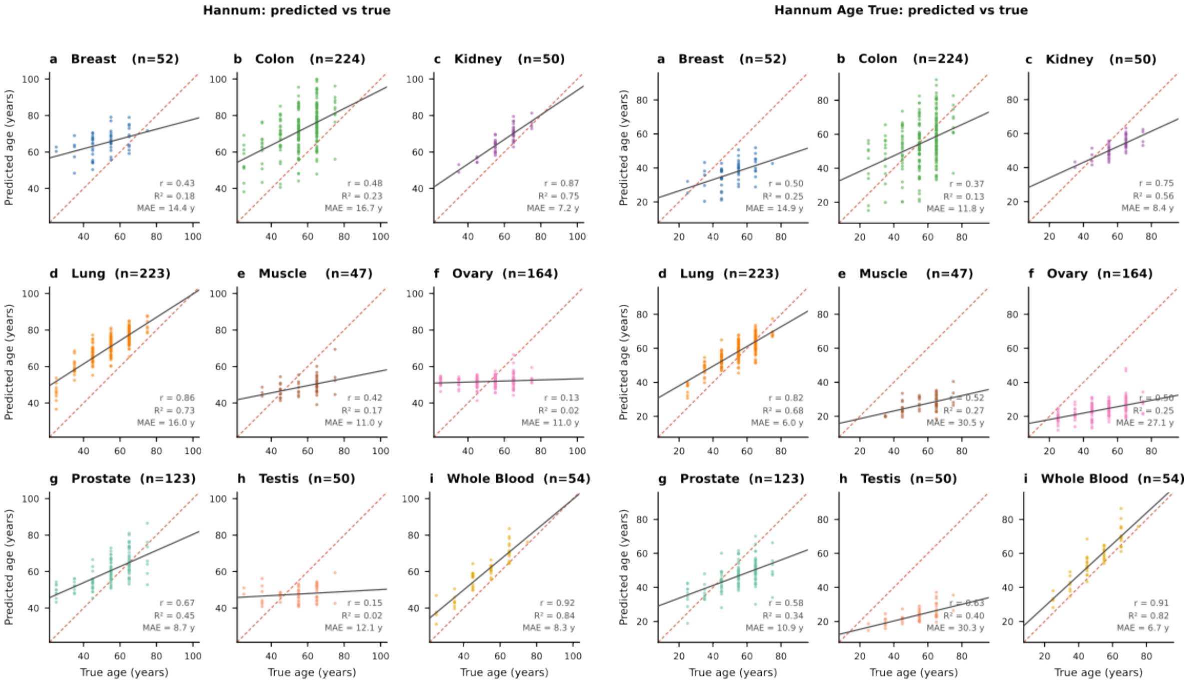


Figure 9: **EpiHydra Hannum clock performance across tissues.** Scatter plots of EpiHydra-predicted age versus true chronological age (left panel) and versus original Hannum clock predictions (right panel) across nine tissue types from GSE213478. Each subplot shows Pearson r, $R^2$, and MAE. Both Hannum and EpiHydra show weak performance outside of whole blood across all tissues.

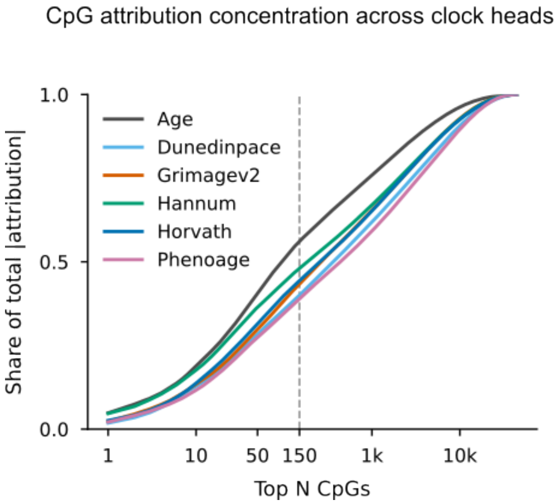


Figure 10: **Cumulative attribution of ranked CpGs across EpiHydra clock heads.** Cumulative sum of mean absolute attribution as a function of the number of top-ranked CpGs, shown for chronological age and all five clock heads. The top 150 CpGs account for over 50% of total absolute attribution across all heads, indicating that EpiHydra's predictions are driven by a compact, consistent set of ageing-associated CpG sites.

### 2 Supplementary Tables

Table 1: Paired comparison of epigenetic age acceleration between untreated and treated HIV-positive participants (n = 81 pairs) for original and EpiHydra clock implementations. Mean difference, Cohen's $d_z$, and 95% confidence intervals are shown. $p$ values are from two-sided Wilcoxon signed-rank tests with Benjamini–Hochberg adjustment applied separately to the original and EpiHydra clocks.

| Clock | Source | Mean diff (yr) | 95% CI | Cohen's $d_z$ | 95% CI | $p$ |
|---|---|---:|---:|---:|---:|---:|
| EpiHydra - age | EpiHydra | −0.79 | [−1.45, −0.08] | −0.26 | [−0.51, −0.03] | 0.008 |
| Horvath | Original | −1.07 | [−1.93, −0.17] | −0.26 | [−0.47, −0.04] | 0.043 |
| | EpiHydra | −1.34 | [−2.09, −0.62] | −0.40 | [−0.64, −0.19] | $< 0.001$ |
| Hannum | Original | −2.38 | [−3.38, −1.34] | −0.50 | [−0.71, −0.31] | $< 0.001$ |
| | EpiHydra | −2.57 | [−3.53, −1.65] | −0.59 | [−0.79, −0.41] | $< 0.001$ |
| PhenoAge | Original | −3.04 | [−4.21, −1.87] | −0.54 | [−0.78, −0.34] | $< 0.001$ |
| | EpiHydra | −3.02 | [−4.20, −1.79] | −0.53 | [−0.78, −0.32] | $< 0.001$ |
| GrimAge | Original | 0.70 | [−0.01, 1.46] | 0.20 | [−0.00, 0.41] | 0.220 |
| | EpiHydra | −0.83 | [−1.71, 0.11] | −0.19 | [−0.47, 0.02] | 0.007 |
| DunedinPACE | Original | 0.21 | [−0.61, 1.07] | 0.06 | [−0.17, 0.28] | 0.790 |
| | EpiHydra | −0.54 | [−1.26, 0.21] | −0.16 | [−0.40, 0.06] | 0.106 |

Table 2: Paired comparison of epigenetic age acceleration between non-smoking and smoking samples from the same HIV-positive participants (n = 49 pairs) for original and EpiHydra clock implementations. Mean difference, Cohen's $d_z$, and 95% confidence intervals are shown. $p$ values are from two-sided Wilcoxon signed-rank tests with Benjamini–Hochberg adjustment applied separately to the original and EpiHydra clocks.

| Clock | Source | Mean diff (yr) | 95% CI | Cohen's $d_z$ | 95% CI | $p$ |
|---|---|---:|---:|---:|---:|---:|
| EpiHydra - age | EpiHydra | 1.25 | [0.16, 2.37] | 0.32 | [0.05, 0.67] | 0.017 |
| Horvath | Original | 2.58 | [1.12, 4.10] | 0.48 | [0.21, 0.81] | 0.003 |
| | EpiHydra | 1.88 | [0.62, 3.09] | 0.42 | [0.14, 0.75] | 0.006 |
| Hannum | Original | 1.61 | [−0.41, 3.47] | 0.23 | [−0.06, 0.56] | 0.065 |
| | EpiHydra | 2.39 | [0.50, 4.11] | 0.37 | [0.07, 0.69] | 0.016 |
| PhenoAge | Original | 5.11 | [2.70, 7.60] | 0.58 | [0.31, 0.88] | $< 0.001$ |
| | EpiHydra | 4.83 | [2.58, 7.27] | 0.58 | [0.33, 0.90] | 0.001 |
| GrimAge | Original | 3.31 | [2.17, 4.43] | 0.78 | [0.54, 1.07] | $< 0.001$ |
| | EpiHydra | 2.81 | [1.44, 4.27] | 0.56 | [0.31, 0.87] | 0.001 |
| DunedinPACE | Original | 3.01 | [2.11, 3.92] | 0.90 | [0.67, 1.21] | $< 0.001$ |
| | EpiHydra | 1.60 | [0.60, 2.55] | 0.44 | [0.16, 0.80] | 0.004 |

Table 3: Summary of datasets used for training, testing, and tissue generalisation in EpiHydra.

| GEO Accession | Array | Tissue | N Samples | Split | Reference |
| --- | --- | --- | ---: | --- | --- |
| GSE40279 | 450K | Whole blood | 656 | Train | Hannum et al., *Mol Cell* 2013 |
| GSE55763 | 450K | Whole blood | 2,639 | Train | Lehne et al., *Genome Biol* 2015 |
| GSE55763 | 450K | Whole blood (technical replicates) | 72 (36 × 2) | Reliability test | Lehne et al., *Genome Biol* 2015 |
| GSE111629 | 450K | Whole blood | 572 | Train | Chuang et al., *Genome Med* 2017 |
| GSE157131 | 450K | Whole blood (African American, GENOA) | 946 | Train | Kho et al., *BMC Med Genomics* 2020 |
| GSE42861 | 450K | Peripheral blood leukocytes | 689 | Train | Liu et al., *Nat Biotechnol* 2013 |
| GSE84727 | 450K | Whole blood | 665 | Test | Hannon et al., *Genome Biol* 2016 |
| GSE169156 | EPIC v1 | Whole blood (childhood cancer survivors) | 2,052 | Train | Song et al., *Genome Med* 2021 |
| GSE210255 | EPIC v1 | Peripheral blood leukocytes (African American, GENOA) | 1,394 | Train | Shang et al., *Nat Commun* 2023 |
| GSE179325 | EPIC v1 | Whole blood | 574 | Test | Barturen et al., *Nat Commun* 2022 |
| GSE213478 | EPIC v1 | Multi-tissue (9 GTEx tissues) | 987 | Tissue Test | Oliva et al., *Nat Genet* 2023 |
| SHCS | EPIC v1 | PBMCs (PLHIV, longitudinal) | 324 (81 × 4) | Blind test | Non-public |

Table 4: EpiHydra training hyperparameters and model configuration.

| Category | Parameter | Value |
| --- | --- | --- |
| Data | Training samples | 6,314 |
| | Validation samples | 1,353 |
| | Test samples | 1,353 |
| | Train / valid / test | 70% / 15% / 15% |
| | Age range (train) | 18.2 – 101.0 years |
| | Random seed | 42 |
| MethylGPT backbone | Model size | Medium |
| | Transformer layers | 6 |
| | Attention heads | 4 |
| | Embedding dimension | 256 |
| | Backbone parameters | 15,938,850 (frozen) |
| LoRA | Rank ($r$) | 32 |
| | Alpha ($\alpha$) | 64 |
| | Trainable parameters | 516,128 |
| | Trainable fraction | 3.24% |
| Attention + MLP head | Head type | Attention pooling |
| | Attention heads | 4 |
| | Learned query vectors | 1 |
| | Dropout | 0.1 |
| | Head parameters | 296,961 |
| Training | Stage 1 epochs (head only) | 10 |
| | Stage 2 epochs (head + LoRA) | 80 |
| | Total epochs | 90 |
| | Batch size | 32 |
| | Learning rate (head, S1) | $1 \times 10^{-4}$ |
| | Learning rate (LoRA, S2) | $3 \times 10^{-4}$ |
| | LR scheduler | Cosine annealing |
| | Weight decay | 0.01 |
| | Gradient clipping | 1.0 |
| | CpG mask ratio | 0.30 |
| | Mask mode | Uniform 70%, high-variance 30% |
| | Model selection | Best validation MAE |
| Performance | Best validation MAE | 2.65 years (epoch 75) |
| | Test MAE | 2.54 years |
| | Test $R^2$ | 0.951 |
| | Test Pearson $r$ | 0.976 |
